# An Ancient interplay between Scribble, Dlg and Vangl controls regeneration in Placozoa

**DOI:** 10.64898/2026.12.28.777225

**Authors:** B. Wright, J. Maddumage, R. Stephens, S. Melrose, L. Newton, H-J. Osigus, A. Sebé-Pedrós, B. Schierwater, M. Kvansakul, P.O. Humbert

## Abstract

The emergence of multicellularity marked a significant evolutionary transition, where unicellular organisms exhibited communication and coordination, albeit lacking traits such as cell differentiation and cooperative resource sharing. This period witnessed both the emergence of the first epithelium and a rapid expansion of cell polarity genes. Placozoans are one of the oldest extant multicellular organisms and they possess many cell polarity genes found in mammals, including those associated with apico-basal and planar cell polarity. Here, we examine the Placozoan species *Trichoplax sp. H2* and the structure and function of Scrib (TaScrib), Dlg (TaDlg), and Vangl-like (TaVangl) genes. We demonstrate that TaScrib and TaDlg mediate polarity signalling in *Trichoplax sp. H2* and that TaScrib and TaDlg co-localise to the lateral borders in epithelial cells. We show that together with TaVangl, TaScrib and TaDlg are functionally required for the proper wound healing and tissue regeneration of Placozoa. We further show using X-ray crystallography their PDZ domains not only harbour highly conserved structures but also display comparable affinities for the planar cell polarity regulator TaVangl, with key atomic interactions between Vangl-Scrib and Vangl-Dlg being conserved between human and *Trichoplax* protein complexes. Collectively, we demonstrate the ancient and conserved nature of cell polarity mechanisms in regeneration – from individual hydrogen bonds to whole-animal behaviour, which is present in both humans and *Trichoplax sp. H2*.

## Introduction

A feature of the evolutionary transition from unicellularity to multicellularity is the spatio-temporal orientation and polarisation of cells, allowing for coordinated migration, cell differentiation and the division of labour^1–4^. Evolutionarily, the diversification of cells and tissue, including the formation of junctions and extracellular matrix, contributed to epithelial sheet formation ^5^. Epithelial sheet formation is driven by a suite of genes that include cell polarity genes responsible for polarising events. The recruitment of unicellular cell polarity genes, such as cdc42, in conjunction with the evolution of new polarity genes, assisted in the establishment of tissue architecture^6,7^. The presence of tissues with tightly controlled architecture that enabled barrier formation, regenerative capacity, adhesion, and communication bestowed multicellular organisms with distinct properties over their unicellular counterparts.

Examination of early branching metazoans (basal metazoans) has been fundamental in understanding the origins and ancient function of cell polarity and its role in tissue architecture. Basal metazoans include four phyla (Ctenophores, Cnidaria, Porifera and Placozoans) and while there is much debate as to the evolutionary order of the four basal metazoan phyla^8–10^, Placozoans are considered the simplest in body form^11^. Many cell polarity genes associated with epithelial polarity, planar cell polarity and junctional polarity arose in basal metazoans^12–14^, but whether these pathways function similarly to bilaterians is yet to be elucidated. Placozoans harbour only half the number of coding genes of humans^13^, but possess key cell polarity genes, and signalling pathways such as Wnt, notch and TGFβ^12,15^. Placozoans comprise four described species, including the Trichoplacidae family (hereafter referred to as *Trichoplax*)^16–18^. *Trichoplax*, from the Greek root translating to “hairy plate”, are flat 1–5 mm sea-dwelling organisms made up of ∼20,000 cells. They have three distinct layers, with over 80% epithelia in the upper and lower layers and nine major somatic cell types^19,20^, including secretory, gland and fibre cells^13,21^. *Trichoplax* are found globally and are highly regenerative animals. With their simple body plan, well-annotated genome, transcriptome, and proteome, and their ability to be functionally manipulated, *Trichoplax* make for an excellent model organism to understand the ancient function of metazoan genes, and how these have evolved functionally over time^17,18^.

Cell polarity is the asymmetric distribution of macromolecules within or between cells, allowing for the polarisation or asymmetry of cells and tissues^22^. Cell polarity events are responsible for cell orientation, directionality, migration, morphogenesis and coordination in multicellular organisms^22–26^. In epithelial tissue, four major cell polarity states can be distinguished: apico-basal cell polarity, front-rear cell polarity, planar cell polarity and asymmetric cell division^27–31^. Apico-basal cell polarity is responsible for the coordination, migration, localisation and scaffolding in epithelial sheet formation^32^. The establishment and maintenance of apico-basal polarity within epithelial cells requires three highly conserved complexes to mutually antagonise each other. The Par, Crumbs and Scribble complexes localise to the apical and basolateral regions of the cell, allowing for polarising events required for tissue architecture and act as a scaffold for signalling molecules^22,25,26,33^.

Scrib is one of three genes that make up the Scribble module. Structurally, it is a scaffolding protein that predominantly interacts with other proteins via its four PSD-95-Dlg-Zo-1 (PDZ) domains. PDZ domains consist of around 90 amino acids in length and bind to short C-terminal PDZ-binding-motifs (PBMs) found in receptors and signalling molecules^26^. The leucine-rich repeats and PDZ domains in Scrib appeared at the advent of multicellularity in basal metazoans, including *Trichoplax*^12^. In bilaterians, Scrib is considered a master regulator of polarity, with various roles in asymmetric cell division, apico-basal polarity, front-rear polarity, planar cell polarity, and cell type specific polarity^26^. Scrib loss of function in *Drosophila* and mammals is associated with increased tumorigenesis, neural tube closure defects, and delayed wound healing^26,34–36^. Discs Large (Dlg) is another PDZ-containing gene of the Scribble module. Dlg acts as a scaffold protein that, in conjunction with Scrib, controls cell polarity^26^. In contrast to Scrib, Dlg is pre-metazoan in origin, being present in the closest living unicellular relatives of animals, the choanoflagellates^12,14^. Dlg consists of three PDZ domains, one SRC-Homology-3 (SH3) domain and a Guanylate Kinase (GuK) domain, with its domain organisation being maintained throughout evolution^12^. Loss of Dlg in *Drosophila* is associated with over proliferation of epithelial cells^37^ and junctional disorganisation^38^. In *C. elegans,* Dlg is associated with the correct positioning and initial assembly of adherens junctions^39^. A key ancillary gene to the Scribble module is Vangl (Van Gogh in *Drosophila*), responsible for correct planar cell polarity and interacts physically and genetically with Scrib to regulate sheet migration events during development^40^. Loss of Scrib or Vangl is associated with neural tube closure defects in mice and humans^36,41,42^.

Here we report the structural and functional characterisation of Scrib, Dlg and Vangl in the ancient metazoan *Trichoplax sp.* H2. Using biochemical and crystallographic analysis we show that the PDZ domains of TaScrib and TaDlg are highly conserved compared to their human counterparts. We show that TaScrib and TaDlg co-localise to the lateral borders of epithelial cells in *Trichoplax sp* H2, and that TaScrib and TaDlg are required for tissue regeneration following wounding. We further demonstrate that TaScrib can functionally rescue wound healing in SCRIB null human epithelial cells. We observed that TaScrib and TaDlg have comparable affinities, as well as utilise the same mechanism of binding and indeed atomic interactions to engage TaVangl as their human homologues. Furthermore, TaVangl is required for wound healing and tissue repair in *Trichoplax sp.* H2. Using one of the first multicellular organism where the Scribble module appeared evolutionarily, we demonstrate that the functional relationship between Scrib, Dlg and Vangl is highly conserved and that these genes act as key regulators of epithelial tissue integrity and tissue regeneration throughout evolution.

## Results

### Scrib and Dlg show high structural conservation throughout evolution from Placozoans to Humans

Across all experiments presented in this paper, we examined the *Trichoplax sp. H2* haplotype, which has a well-annotated genome, transcriptome and proteome, together with an available single-cell transcriptome^13–15,43,44^. To determine the structural conservation of polarity proteins in *Trichoplax*, we first examined Dlg. Humans express four different DLG orthologs, DLG1–4 with DLG5 being a related but divergent paralog^26^. Comparative domain analysis shows the PDZ, SH3 and GuK domains are present and in the same sequential order from *Trichoplax* Dlg (TaDlg) to human DLG1 **(Fig 1A)**. Notably at the N-terminus, TaDlg lacks the DLG1 L27 domain, which is typically required for homodimerisation^45^ and present in higher order species such as vertebrates. Specific functional experiments will be required to determine whether the N-terminus of TaDlg can still confer this function. When we compared sequence and amino acid similarities between species, we found a high degree of conservation for all PDZ domains (**Fig 1A, Supp Fig 1**). We next determined the crystal structures of *Trichoplax sp. H2* and compared them to human DLG4 (**Fig 1B**). Structures were obtained for TaDlg1 PDZ1 and TaDlg1 PDZ3 (**Fig 1B (i,iii)**), revealing that TaDlg PDZ1 adopts the canonical PDZ domain fold comprising a compact globular β-sandwich structure with six β-strands and two α-helices. Superimposition of TaDlg PDZ1with human DLG4 PDZ1 (PDB ID: 6SPV), yielded a root-mean-square deviation (RMSD) of 0.608 Å over 83 Cα atoms **(Figure 1B (ii)**), indicating a near identical fold between TaDlg PDZ1 and human DLG4 PDZ1. Similar results were obtained for TaDlg PDZ3 and human DLG4 PDZ3 (PDB ID 3I4W) (RMSD: 0.511 Å over 70 Cα atoms, **Fig. 1B (iv)**). These findings demonstrate that *Trichoplax* Dlg is highly conserved with human DLG from sequence to structure.

**Figure 1.**
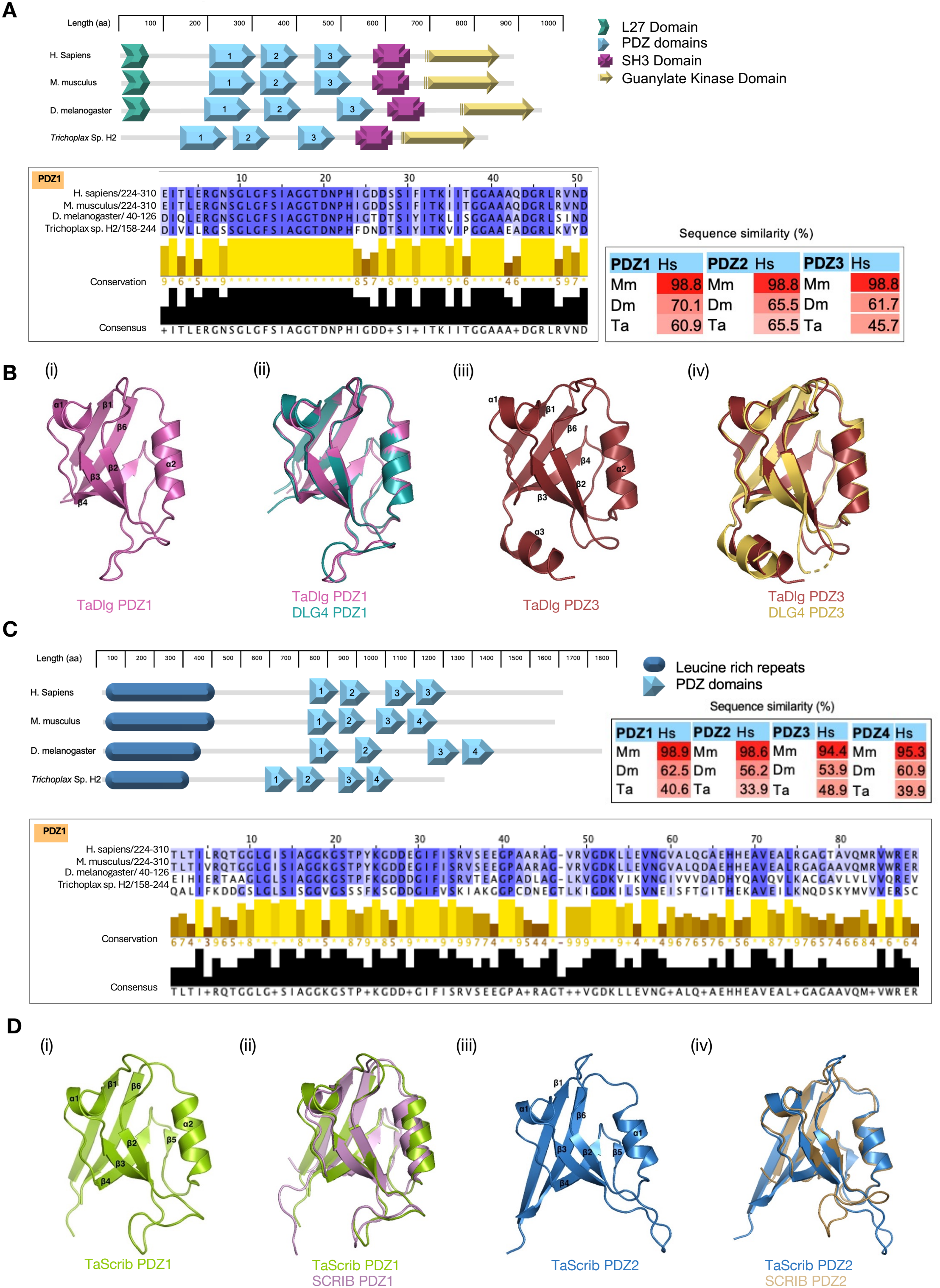
Dlg and Scribble domain architecture and structure are conserved in the early metazoan, *Trichoplax*. A. Domain and sequence conservation of *Trichoplax* Discs Large (TaDlg). Amino acid residue sequences were compared between the Discs Large (Dlg) gene in humans, mouse, flies and *Trichoplax sp. H2* animals. L27 domains are present at the N-terminus (green) of all animals except *Trichoplax sp. H2*. Three highly conserved PDZ domains are present in all animals (blue), as well as SH3 domains (magenta) and guanylate kinase domains (gold). Dlg sequence similarity compared amino acid residues to human DLG gene (PID: Q12959), with sequence similarity shown as a percentage compared to human DLG. Alignment of amino acid residue conservation of PDZ1. Deep purple shows fully conserved residues, light purple represents residues partially conserved. Sequences were aligned in Clustal Omega and represented in JalView. **B. Crystal structures of TaDlg PDZ domains.** (i) Ligand-free TaDlg PDZ1. (ii) Superimposition of TaDlg PDZ1 (pink) with human DLG4 PDZ1 (cyan). (iii) Ligand-free TaDlg PDZ3. (iv) Superimposition of TaDlg PDZ3 (bronze) with human DLG4 PDZ3 (gold). C. Domain and sequence conservation of *Trichoplax* Scribble (TaScrib). Amino acid residue sequences were compared across the Scribble gene in humans, mouse, flies and *Trichoplax sp. H2* animals, including leucine rich repeats at the N-terminus (dark blue) and PDZ domains (light blue). Scribble protein sequence similarity comparison of TaScrib to the human SCRIB gene (PID: Q14160), with sequence similarity shown as a percentage of human SCRIB. **D. Crystal structures of Scribble PDZ domains.** (i) Ligand-free TaScrib PDZ1. (ii) Superimposition of TaScrib PDZ1 (green) with human SCRIB PDZ1 (violet). (iii) Ligand-free TaScrib PDZ2. (iv) Superimposition of TaScrib PDZ2 (blue) with human SCRIB PDZ2 (brown).

We next wanted to compare domain features of the Scribble protein. BLAST analysis of the same four species revealed conservation of the leucine rich repeats and all four PDZ domains from *Trichoplax* to humans (**Fig 1C, Supp Fig 1D).** Sequence and amino acid similarity showed conserved sequences of the PDZ domains of all species. We next determined the crystal structures of TaScrib PDZ1 and PDZ2 domains (**Fig 1D**). Examination of the 3D structure revealed both PDZ domains consisted of a compact globular fold of two α-helices and six β-strands forming a β-sandwich structure **(Fig 1D (i,iii))**. When TaScrib PDZ1 was superimposed with human SCRIB PDZ1 (PDB ID: 5VWC) an RMSD of 0.902 Å over 84 Cα atoms was observed, indicating a near identical fold **(Fig 1D (ii))**. Similarly, when TaScrib PDZ2 was superimposed with SCRIB PDZ2 (PDB ID: 7JO7) an RMSD of 0.709 Å was yielded over 72 Cα atoms **(Fig 1D (iv))**. These results support the highly conserved nature of both Scribble and Dlg at a domain and structural level from early evolution to humans.

### TaDlg and TaScrib are expressed in Trichoplax epithelial cells and localise to cellular junctions

We next wanted to understand the expression of TaDlg and TaScrib in *Trichoplax* cells and examine whether, similarly to their mammalian counterparts, they show polarised expression in the epithelium^46–49^. *Trichoplax* are tri-layered animals, consisting of a thin upper epithelium, fibre cells stretching through the centre of the animal and a dense lower epithelium comprising epithelial cells, gland cells and lipophil cells **(Fig 2A)**. Using a single-cell database of *Trichoplax*^50^, we examined mRNA transcript expression of *TaDlg* and *TaScrib*. Both *TaDlg* and *TaScrib* were broadly expressed in most cell types including epithelium, with relative expression of *TaDlg* mRNA greatest in lipophil cells and upper epithelium cells (**Fig 2B(i))**, while relative expression of *TaScrib* mRNA was greatest in fibre cells, albeit lower than *TaDlg* expression **(Fig 2B(ii))**. In human epithelial cells, both SCRIB and DLG1 localise to the basolateral borders^26,51,52^. Thus, to determine the subcellular localisation of TaDlg and TaScrib proteins in *Trichoplax* we used immunofluorescence confocal microscopy. Fixed *Trichoplax sp. H2* samples were probed with polyclonal antibodies raised in rabbit to TaScrib PDZ1 and TaDlg PDZ1 domains and examined by immunofluorescence microscopy **(Fig 2C)**. Localisation of anti-TaDlg was to the borders of the upper epithelial cells in a reticular pattern (**Fig 2C(i)**). We further utilised an antibody raised against human DLG4 that detects all human DLG orthologs^53^ previously used in *Trichoplax*^21^ (designated “pan-MAGUK”). Immunofluorescent imaging revealed near identical patterning of TaDlg and pan-MAGUK antibody signal, consistent with the notion that the pan-MAGUK antibody may be able to recognise the endogenous TaDlg within *Trichoplax sp. H2* **(Fig 2C(ii))**. This was confirmed following loss of the pan-MAGUK antibody signal on immunofluorescence studies with treatment of whole *Trichoplax* with TaDlg specific RNA interference (see **Fig 3A(iii)**). In *Drosophila* and vertebrates, Dlg and Scrib colocalise basolaterally in epithelial cells. To determine if this was a property of their counterparts in Placozoans, we examined the expression of endogenous TaScrib and TaDlg (using pan-MAGUK antibody signal as a surrogate marker for TaDlg) in *Trichoplax sp. H2* epithelium. Our data shows that pan-MAGUK and TaScrib signals colocalise at the ventral epithelial surface, which is consistent with data from *Drosophila* and mammalian epithelia **(Fig 2C(iii))**. Interestingly, in the centre of the animal, TaScrib localised to fibre cells in perinuclear puncta, highlighting tissue dependent localisation in *Trichoplax* **(Supp Fig 2).** Together, our results demonstrate polarised co-localisation of Scrib and Dlg homologues in *Trichoplax* epithelium, suggesting an important common function for the Scribble module in epithelial function and maintenance.

**Figure 2.**
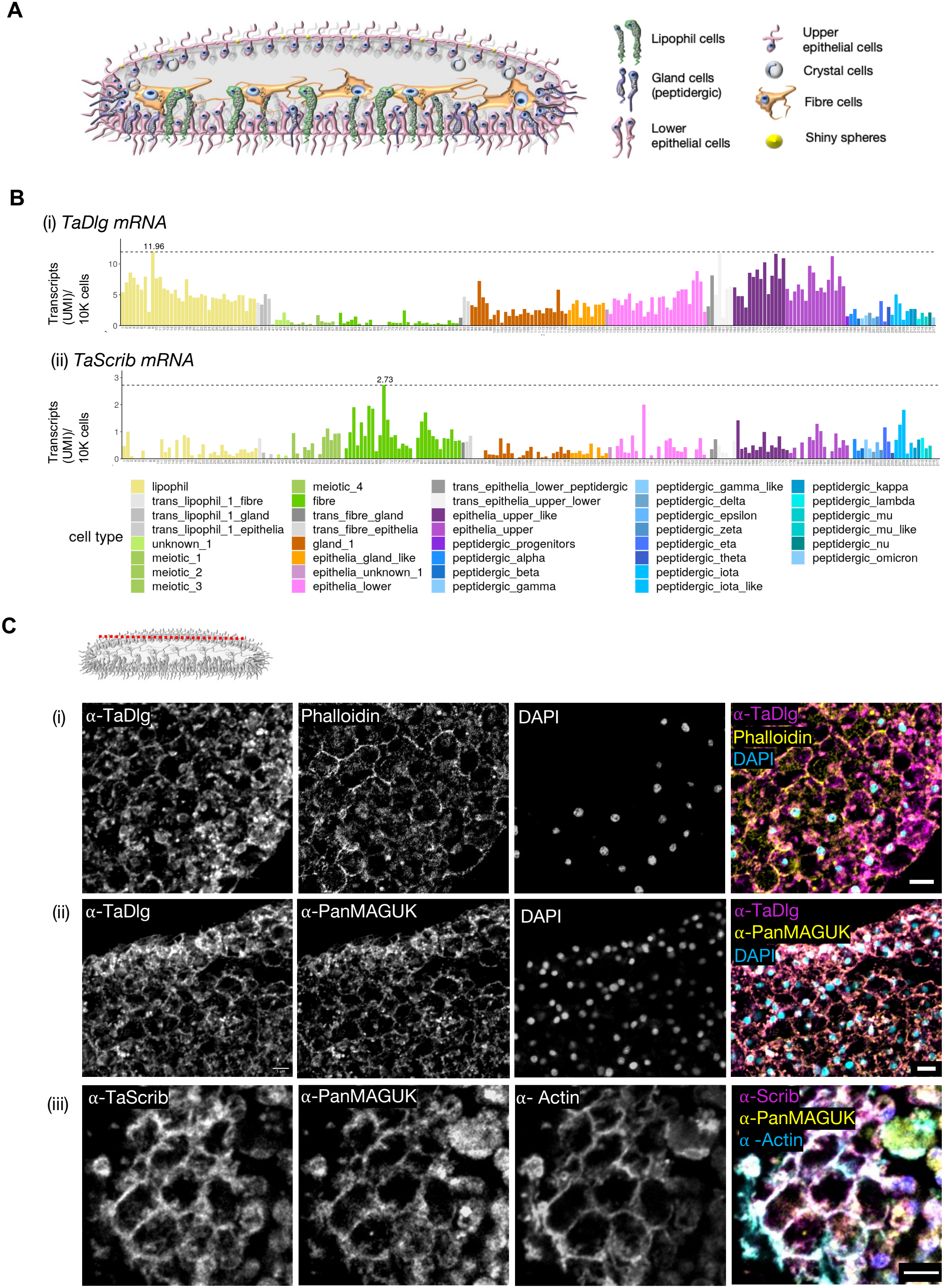
*Trichoplax* polarity complex proteins Dlg and Scribble colocalise to epithelial junctions in *Trichoplax in vivo*. A. Schematic representation of *Trichoplax.* Schematic representation of *Trichoplax* and the different cell types and their approximate location within the animal. The upper layer consists of upper epithelial cells (pink), shiny spheres (yellow) and crystal cells (grey). The centre of the animal has stretching fibre cells (gold), while the lower layer and margins consist of epithelial cells (pink), gland cells (purple) and lipophil cells (green) **B. mRNA expression of TaDlg and TaScrib.** Single cell data was mined from Placozoan cell atlas (https://sebelab.crg.eu/placozoa_cell_atlas/). Each bar graph represents transcript counts per 10,000 cells. (i) details mRNA expression of TaDlg, (ii) mRNA expression of TaScrib transcripts C. Co-localisation of TaDlg and TaScrib proteins in the upper epithelium of *Trichoplax*. (i) *Trichoplax sp. H2* was probed with α-TaDlg, phalloidin and DAPI shown in individual channels (greyscale). Merged images show α-TaDlg (magenta) and phalloidin (yellow) localise to the lateral borders of cells with nuclear DAPI (blue) visible in some cells. Scale bar represents 5μM. (ii) Comparison of α-TaDlg with a previously characterised marker denoted “α-PanMAGUK”, recognised in *Trichoplax* by a cross-reacting antibody originally raised against human DLG proteins (*see Smith et al, 2014*), represented in greyscale individual channels. Complete co-localisation in merged image of α-TaDlg (magenta) with α-PanMAGUK (yellow) is consistent with notion that antibodies recognise the same protein, TaDlg (see also Fig 3a (iii) and text). Scale bar represents 5μM. (iii) When *Trichoplax* animals were probed with α-TaScrib, α-PanMAGUK and α-Actin, each showed reticular pattern with localisation to lateral borders of cells in individual channels (greyscale). Co-localisation was observed in the merged image of α-TaScrib (magenta), α-PanMAGUK (yellow) and α-Actin (blue) indicating that TaScrib and TaDlg co-localise in epithelial cells of *Trichoplax*. Scale bar represents 5μM.

**Figure 3.**
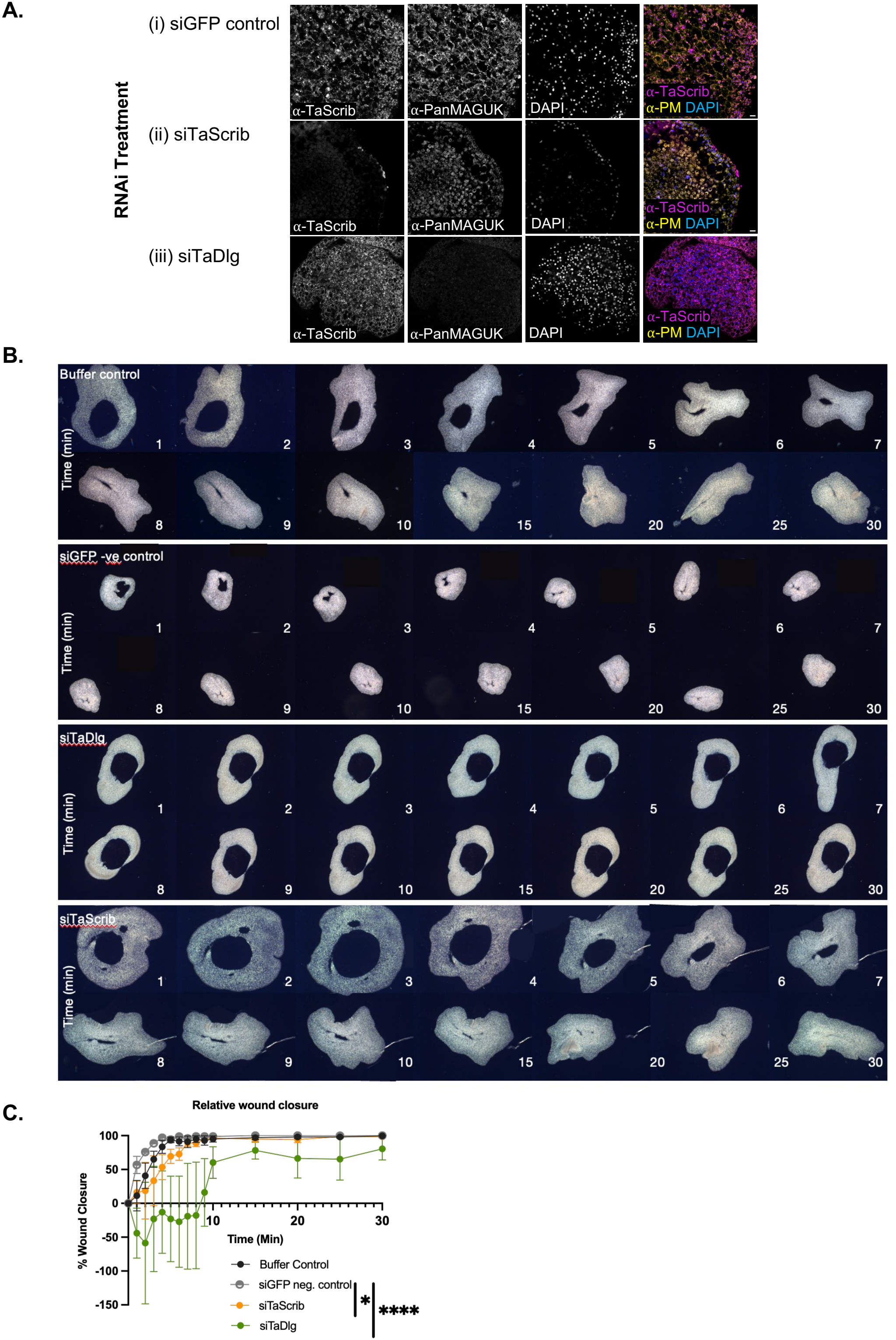
TaDlg and TaScrib are required for wound healing in *Trichoplax*. A. Specific depletion of TaScrib and TaDlg protein using siRNA treatment in *Trichoplax* . *Trichoplax* sp. H2 animals were exposed to 24hours of siRNA treatment using siGFP, siTaScrib or siTaDlg. Animals were fixed then probed for α-TaScrib, α-PanMAGUK, and DAPI and the upper epithelium was imaged using confocal microscopy. Scale bar represents 5μM. B. Morphological analysis of *Trichoplax* reveals TaScrib and TaDlg are required for efficient wound healing *in vivo* si-treated *Trichoplax* wound healing. *Trichoplax sp. H2* animals were exposed to 24 hours of siRNA treatment before being wounded with an acupuncture needle. DIC images were taken every minute for the first 10 minutes post-wounding, then in 5-minute intervals thereafter. Buffer only and siGFP were used as controls. Images are from a set of 5 independent experiments. **C. Quantification of wound healing.** DIC contrasting images were fed into a purpose designed wound healing analyser through FIJI, data was compiled in excel and represented in GraphPad Prism 11. Significance was calculated using paired t-test, with significance being * >0.05 and **** >0.0001. Graph show mean and error bars represent standard error of mean (SEM). Relative wound closure represents time in minutes for an animal to reach full healing (100%). Negative percentages represent the expansion of the wound from its initial wounding size, shown at 0%.

### TaScrib and TaDlg are required for regenerative epithelial repair and wound healing in Trichoplax

Due to the known functions of Scribble and Dlg in epithelial wound healing in mammals^35,54–57^, we examined the role of TaScrib and TaDlg in wound healing in *Trichoplax sp. H2*. Placozoans show a remarkable capacity for rapid scarless wound healing following mechanical damage with tissues regenerating within minutes^19,58^ (**Supp Movie 1)**. To examine the function of TaScrib and TaDlg in wound healing, we used RNA interference (siRNA) to knock down expression of these proteins in *Trichoplax sp. H2* **(Fig 3, Supp Fig 3)**. Animals were treated with double stranded siRNAs against TaScrib or TaDlg for 24 hours then either fixed for knockdown validation or wounded to determine healing capacity and kinetics. Staining of fixed animals with α-TaScrib, α-PanMAGUK, and DAPI showed that siRNA knockdown of TaScrib and TaDlg could decrease dramatically their respective signals compared to controls **(Fig 3A)**. RT-PCR analysis of *TaScrib* and *TaDlg* mRNA also confirmed knockdown **(Supp Fig 3).** RNAi treated animals were wounded with an acupuncture needle and the wound was examined and quantified over a 30-minute period **(Fig 3B, C)**. Compared to control, animals treated with siTaDlg lost their capacity to contract, with some animals losing integrity and continuing to expand greater than the initial wound, and some animals unable to heal within 30 minutes (**Fig 3B**). Quantitation of wound healing showed that animals depleted of TaDlg showed a consistent strong phenotype when compared with control (P<0.0001, **Fig 3C**) demonstrating TaDlg is required for wound healing in *Trichoplax sp. H2*. Animals treated with siTaScrib showed a comparatively weaker but consistent impact on wound healing (P=0.0032, **Fig 3C)**. While control animals show dynamic movement in their attempts to heal a wound, siTaScrib treated animals had a period of arrest between t=1 to t=3 minutes before showing the same expansion/contraction movements of control *Trichoplax* healing, indicating TaScrib may regulate initial contractile events in *Trichoplax* wound healing.

### Trichoplax Scribble can rescue the wound healing and directed migration defects of human SCRIB deficient epithelial cells

With both TaScrib and TaDlg required for wound healing in *Trichoplax*, we wanted to examine whether *Trichoplax* polarity genes had the capacity to functionally complement human knockout cell lines. MCF10A epithelial monolayers depleted of human Scribble, *SCRIB*, show defects in directed migration and wound closure following a scratch wound^59^. Stable CRISPR-Cas9 derived *SCRIB^-/-^* cell lines were either complemented with human *SCRIB* or *Trichoplax TaScrib*. Knockout of SCRIB and stable re-expression of SCRIB or TaScrib were confirmed by western blot analysis **(Fig 4A)**. To measure wound healing, *SCRIB* knockout cell lines were exposed to mitomycin-C to inhibit proliferation before being scratched and images taken every hour to determine the cells’ capacity to migrate on a 2D-plane, similar to that seen in wound healing. The percentage of wound closure was measured over 20 hours and quantified **(Fig 4B)**. *TaScrib* was able to rescue the phenotype and closed the wound faster than SCRIB^(-/-)^ cells (p<0.0001), similar to that seen in human SCRIB complemented cells (p<0.0001). We next wanted to determine the capacity for *TaScrib* to control polarized migration in a directed cell migration assay **(Fig 4C, Supp Fig 4).** *TaScrib* was able to rescue the directed migration phenotype of *SCRIB^-/-^* cells showing a significant improvement in migration compared to control (p=0.0071). Together, these data indicate that TaScrib can regulate both wound healing and directed migration in human epithelial cells and futher demonstrates an ancient role for these proteins in epithelial regulation and wound healing. Our data supports a highly conserved cooperative function for Scribble and Dlg in epithelial function throughout evolution.

**Figure 4.**
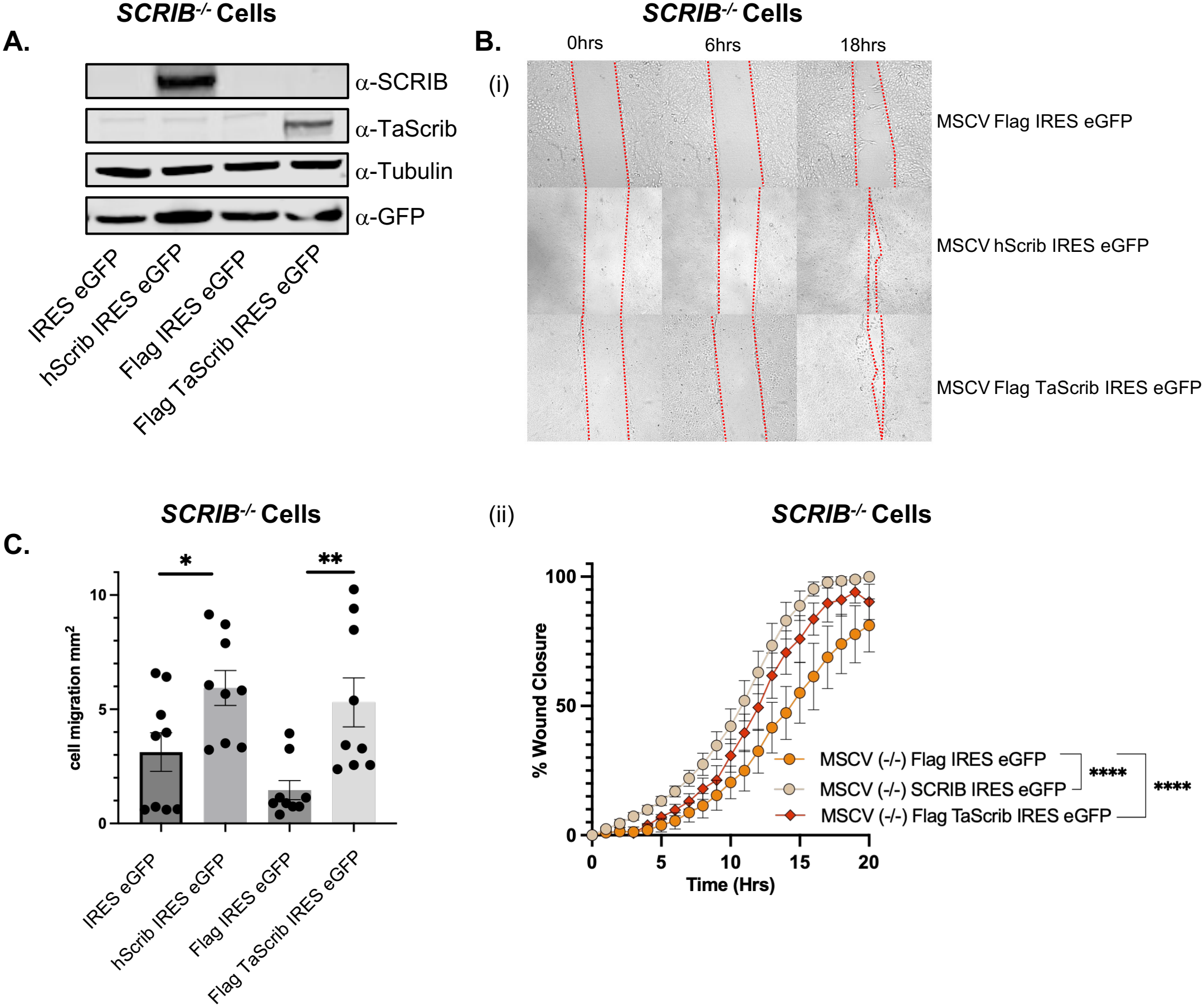
Heterologous expression of TaScrib in SCRIB-null-human epithelialMCF10A cells rescues directed migration and wound healing phenotypes. A. Stable expression of TaScrib in SCRIB^-/-^MCF-10A epithelial cells stably transfected with TaScrib. Cell lysate stably transfected with eGFP control, SCRIB IRES eGFP, Flag IRES eGFP control and Flag TaScrib IRES eGFP constructs, were analysed for expression by Western Blot against SCRIB, TaScrib and loading controls Tubulin and GFP. Results representative of 3 independent experiments, full blots can be found in supplementary data. B. TaScrib rescues the wound healing defects of SCRIB^-/-^MCF-10A *in vitro*. (i) Scratch wound assays over an 18-hour period with MCF-10A stably transfected cells. Cells were plated and left overnight to form a uniform sheet layer before being exposed to mitomycin-C (preventing cell division) and a scratch made through the middle of the cells. Images were taken every hour for 20 hours. Cells were plated in triplicate and representative of four independent experiments (ii) quantifies the percentage change in area of the wound over a 20-hour period. Replicate area results were normalised as a percentage of wound healing, then graphed over time, with a significant difference observed between control Flag IRES eGFP and Flag TaScrib IRES eGFP (p<0.0001) and Flag IRES eGFP and SCRIB IRES eGFP (p<0.0001). significance was measured using paired t-test. **C. TaScrib rescues the directed cell migration defects of SCRIB^-/-^MCF10A cells in transwell assays.** Stably transfected cells were plated on transwell membranes to calculate directed cell migration through a membrane towards EGF-supplemented media. Migration was measured post fixation and staining with DAPI, measuring cell migrating through the membrane per mm^2^, with significance between eGFP and SCRIB IRES eGFP (p=0.025) and Flag IRES eGFP and TaScrib IRES eGFP being (p=0.0071). Significance measured by paired t-test. Each experiment was run with triplicates and are representative of three independent experiments. Example transwell imaging can be found in supplementary data.

### The PDZ-binding motif (PBM) of TaVangl is structurally conserved between Trichoplax and humans and physically interacts with TaScrib and TaDlg

Having shown that TaScrib and TaDlg are structurally and functionally conserved in *Trichoplax*, we next wanted to examine whether some of its key functional interactions may also be conserved through evolution. Vangl is a four-pass transmembrane protein associated with planar cell polarity and Wnt signalling and has been shown to interact genetically and physically with Scribble and Dlg in multiple animal models via their PDZ domains^36,40^, which preferentially bind to short C-terminal motifs known as PDZ-binding motifs^60^(PBMs, **Fig 5A (i))**. Of note, the four C-terminal amino acids ETSV of the Vangl PBM are 100% conserved from humans to *Trichoplax sp. H2* **(Fig 5A(ii)).** Using isothermal titration calorimetry (ITC) we determined the affinities of TaVangl PBM to TaDlg PDZ domains with dissociation constants (K_D_) values of 19.3 µM for PDZ1, 24.0 µM for PDZ2 and 19.8 µM for PDZ3, while TaScrib displayed K_D_ values of 18.6 μM for PDZ1 and 13.2 μM for PDZ2 **(Fig 5B).** These results are consistent with previously reported binding affinities, one study found human SCRIB PDZ3 binding K_D_ of 5µM^61^, while a second found binding affinities of human SCRIB PDZ 1, 2 and 3 domains (24.5µM, 45.1µM, and 40.2µM respectively) with VANGL2^62^. To understand the mode of binding that underpins TaVangl PBM and TaDlg, crystal structures of relevant TaDlg PDZ domains bound to TaVangl PBM were determined **(Fig 5C)**. Both TaDlg PDZ domains engage the C-terminal end of TaVangl PBM within their hydrophobic binding groove formed by the β1-β2 loop **(Fig 5C (i,ii))**. Both TaDlg PDZ1 and PDZ2 main and side chain mediated interactions occur along the TaVangl PBM (and are conserved), with some minor variation in key binding sites **(Fig 5C (iii,iv)).** We next solved the structures of TaScrib PDZ1 and TaScrib PDZ2 bound to TaVangl PBM **(Fig 5D (i,ii))**. Both TaScrib PDZ1 and TaScrib PDZ2 interact with TaVangl PBM via their canonical ligand binding groove formed within the six β strands and two α helices, consistent with other higher order species^63^. TaVangl PBM interacts in an antiparallel arrangement with the 2β strand of the TaScrib PDZ1 and PDZ2. When bound structures were overlayed with ligand-free structures, there was no significant evidence of movement of their secondary structures **(Supp. Fig 5 and Supp Tables 1-4).** Since no Human DLG PDZ:Vangl complex structures were available, we next compared the binding of TaDlg PDZ:TaVangl PBM complex with Human DLG1 PDZ1:APC complex (PDB ID: 3RL7)^64,65^ **(Fig 5E (i, ii)).** It was found that key interactions that mediate APC PBM binding to human DLG1 PDZ are also used in TaDlg PDZ1:TaVangl PBM binding, with K231^PDZ^^1^ the only unique interaction identified **(Supp Fig 5C)**. We found that when TaDlg PDZ1:TaVangl PBM and DLG1 PDZ1:APC complex was superimposed, it yielded an RMSD of 0.526 Å over a 75 Cα atoms **(Fig 5E (i))**, while TaDlg PDZ2:TaVangl PBM and DLG1 PDZ1:APC complex (PDB:4G69) yielded an RMSD of 0.559 Å over 79 Cα atoms **(Fig 5E (ii))**. When we examined the properties of Scribble and Vangl PBM, it was found that they remain conserved through evolution, demonstrated by the superimposition of TaScrib PDZ1:TaVangl PBM and SCRIB PDZ1: VANGL2 PBM having an RMSD of 0.618 Å over 82 Ca atoms, while TaScrib PDZ2:TaVangl PBM and SCRIB PDZ2:VANGL2 PBM had an RMSD of 0.466 Å over 73 Ca atoms **(Fig 5E (iii, iv)).** All ligand-bound structures demonstrated a well conserved binding groove, however overall, seven unique interactions were found in TaScrib PDZ1:TaVangl PBM (L689, G690, F691, S692, I693, S710 and H743) and a single new interaction (R751) was observed in TaScrib PDZ2:TaVangl PBM **(Supp Fig 5D).** Our data confirm a highly conserved fold, sequences and mode of interaction, and supports interactions with known interactors in higher order species. Our data indicates that grooves in TaScrib and TaDlg are highly conserved and are capable of binding to TaVangl.

**Figure 5.**
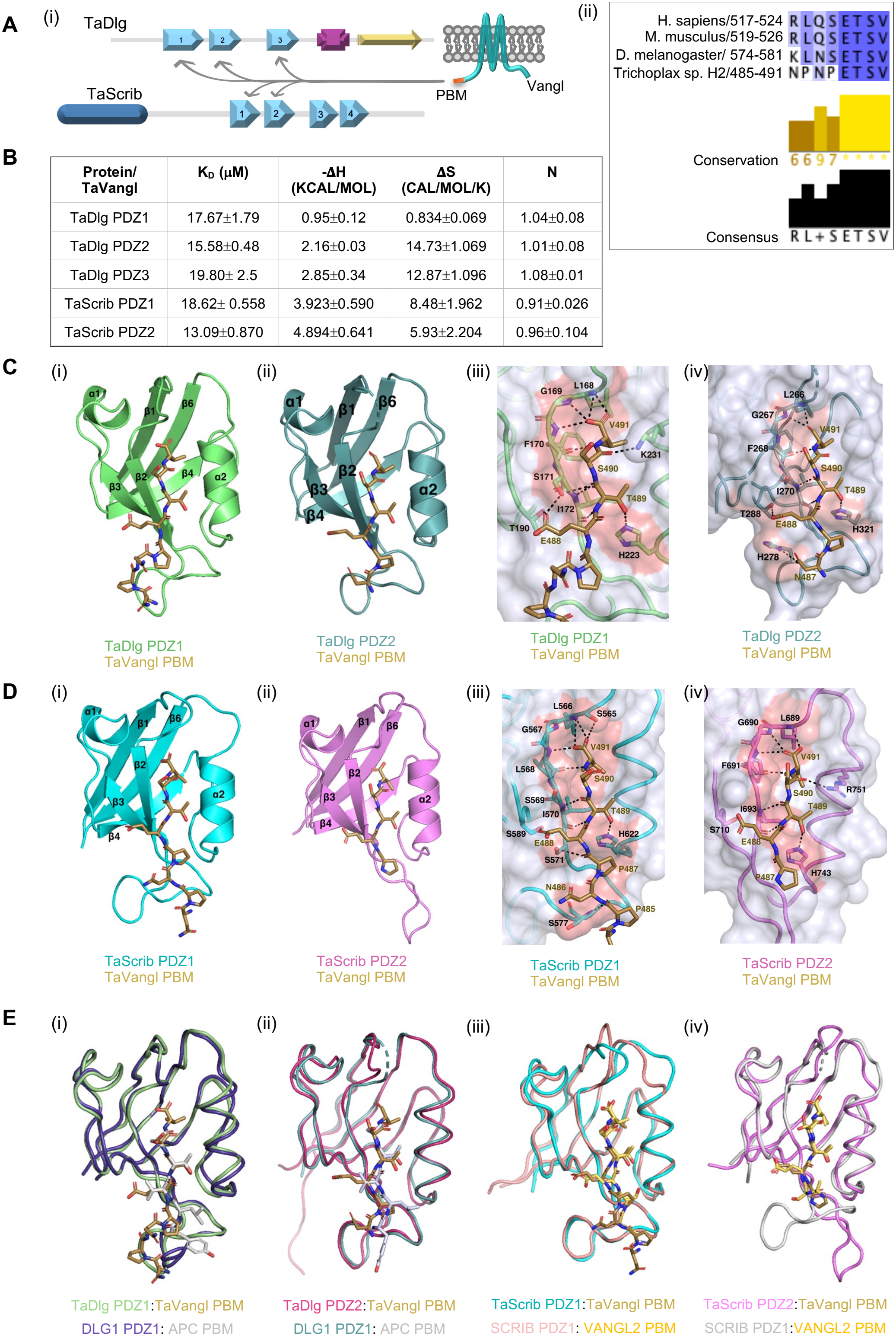
The PDZ-binding motif of TaVangl is structurally conserved between *Trichoplax* and humans and physically interacts with TaScrib and TaDlg. A. TaVangl interactions with TaScrib and TaDlg. (i) Schematic drawing summarising the confirmed interactions of TaVangl PDZ binding motif with TaDlg and TaScrib (see below). (ii) Protein sequences were compared across the Vangl PBM of human, mouse, *Drosophila* and *Trichoplax sp. H2*. Sequences were aligned in clustal omega and represented in JalView. B. Isothermal Titration Calorimetry of TaVangl with TaDlg and TaScrib. Binding affinities were measured between TaVangl peptide and the PDZ domains of TaDlg PDZ1, PDZ2 and PDZ3, and the PDZ domains of TaScrib PDZ1 and PDZ2. K_D_ (mM) is the dissociation constant, measured in micromolar. −ΔH (kcal/mol) is the negative of enthalpy change of binding, measured in kilocalories per mole. ΔS (cal/mol/K) is the entropy change of binding, measured in calories per mole per kelvin. N is the stoichiometry of interaction. C. Crystal structures of TaDlg:TaVangl PBM complexes. (i) Complex ofTaDlgPDZ1 (green) and TaVangl PBM (gold), and (ii) TaDlgPDZ2 (teal) bound to TaVangl PBM (gold) shown in cartoon form with TaVangl peptide shown in stick form. Interactions between key atomic contacts are shown in (iii) and (iv) with TaDlg PDZ1 and C-terminal end of TaVangl PBM peptide being buried in the hydrophobic pocket, created by β1-β2 loop and consisting of L168PDZ1, G169PDZ1, and F170PDZ1. The C-terminus of the peptide interacts directly with L168PDZ1, G169PDZ1, and F170PDZ1. The main chain V491Vangl engages directly with F170PDZ1. Additional interactions include: S490Vangl and the side chain of K231PDZ1, and with the main chain T489Vangl interacting with S171PDZ1 and I172PDZ1. Hydrogen bonds are formed between side chain T489Vangl and H223PDZ1 and among the side chain of E488Vangl and the side chains of S171PDZ1 and T190PDZ1. Side chain interactions are represented by dashed black lines. TaDlg PDZ2 interacts with TaVangl PBM in a similar manner to Dlg PDZ1 The C-terminal V491Vangl is nested within the hydrophobic groove and interacts with L266PDZ2 G267PDZ2 and F268PDZ2. S490Vangl, T489Vangl and E488Vangl interact with I270PDZ2, H321PDZ2 and T288PDZ2 respectively. A unique interaction for TaDlg PDZ2 with TaVangl PBM include N487Vangl with H278PDZ2. **D. Crystal structures of TaScrib:TaVangl PBM complexes.** (i) Structures of complexes between TaScrib PDZ1 (cyan) and TaVangl PBM (gold) and (ii) between TaScrib PDZ2 (magenta) and TaVangl PBM (gold) showing key amino acids involved in interactions. (iii) Atomic contacts between TaVangl PBM peptide and TaScrib PDZ1 are detailed, with the hydrophobic pocket of PDZ1:Vangl complex consisting of S565PDZ1, L565PDZ1, and G567PDZ1, L568PDZ and L629PDZ1. The C-terminus of the TaVangl PBM interacts with TaScrib PDZ1 main chain via S565PDZ1, L565PDZ1, and G567PDZ1. TaVangl PBM V491Vangl main chain interaction is with L568PDZ1 and the side chain of V491Vangl is accommodated by L629 PDZ1. The formation of H-bonds is evident between T489Vangl: I570PDZ1, H622PDZ1; E488Vangl: S589PDZ1; P487Vangl: S571PDZ1 and P485Vangl: S577PDZ1. (iv) TaScrib PDZ2:TaVangl PBM complex, V491Vangl is confined to the hydrophobic groove created by the main chain PDZ2 residues; S688PDZ2 L689PDZ2, G690PDZ2, F691PDZ2, and L750PDZ2. TaVangl PBM carboxyl group forms hydrogen bonds with the main chain of TaScrib PDZ2 L689PDZ2, G690PDZ2, and F691PDZ2. Unlike TaScrib PDZ1:Vangl complex, TaScribPDZ2:Vangl, S490Vangl interacts with R751PDZ2 via a H-bond. Similar to TaScrib PDZ1:TaVangl complex, T489Vangl and E488Vangl forms H-bonds with the main chain on TaScrib PDZ2 via I693PDZ2, H743PDZ2 and S710PDZ2. E. Comparison of human and *Trichoplax* Vangl binding sites in Dlg and Scrib PDZ domains. (i) Superimposition of TaDlg PDZ1 (green) bound to TaVangl PBM (gold) and DLG4 PDZ1 (purple) to APC PBM (white), showing their orientation sitting within the binding groove and (ii) Superimposition of TaDlg PDZ2 (magenta) bound to TaVangl PBM (gold) and DLG4 PDZ2 (teal) bound to APC PBM (white). The binding groove residues remain conserved between the two complexes; where L168PDZ1, G169PDZ1, F170PDZ1 S171PDZ1, I172PDZ1, T190PDZ1 and H223PDZ1 in the binding groove of *Trichoplax* TaDlg PDZ1: TaVangl PBM are also apparent in the binding groove of human DLG1 PDZ1: APC complex. (iii) Superimposition of TaScrib PDZ1 (cyan) bound to TaVangl PBM (gold) and SCRIB PDZ1 (Pink) bound to TaVangl PBM (yellow), showing their orientation sitting within the binding groove. (iv) Superimposition of TaScrib PDZ2 (pink) bound to TaVangl PBM (gold) and SCRIB PDZ1 (silver) to TaVangl PBM (yellow), showing their orientation sitting within the binding groove.

### TaVangl is required for wound healing and tissue regeneration in Trichoplax

After establishing that TaVangl PBM interacts with TaScrib and TaDlg, we examined whether TaVangl played a role in wound healing in *Trichoplax*. We first used the single-cell database^50^ to determine mRNA transcript expression of *TaVangl* in *Trichoplax sp. H2*. TaVangl mRNA expression was noted in epithelial cell types, where *TaScrib* and *TaDlg* mRNA expression had already been identified and highest comparatively in gland cells (**Fig 6A**). We next wanted to determine if TaVangl played a role in wound healing for *Trichoplax sp. H2*, as reported in mammals^54^. siRNA was used to knock down expression of *TaVangl* in *Trichoplax*, and animals were wounded 24-hours post treatment with wound healing capacity analysed **(Fig 6B)**. Knockdown of *TaVangl* mRNA by siRNA was confirmed via qPCR with a 94.1% reduction in mRNA expression compared with control (**Fig 6D**). *TaVangl* RNAi treated animals demonstrated a marked inability to heal, with the animals showing loss of contractility, expanding past their original wound size and were unable to resolve the wound within 30 minutes. Many of the animals demonstrated a negative wound healing rate, indicating they were expanding, rather than contracting **(Fig 6C)**. Taken together, these results suggest TaVangl is necessary for wound healing in *Trichoplax*, with the loss of expression resulting in almost ablation of healing potential of the animals.

**Figure 6.**
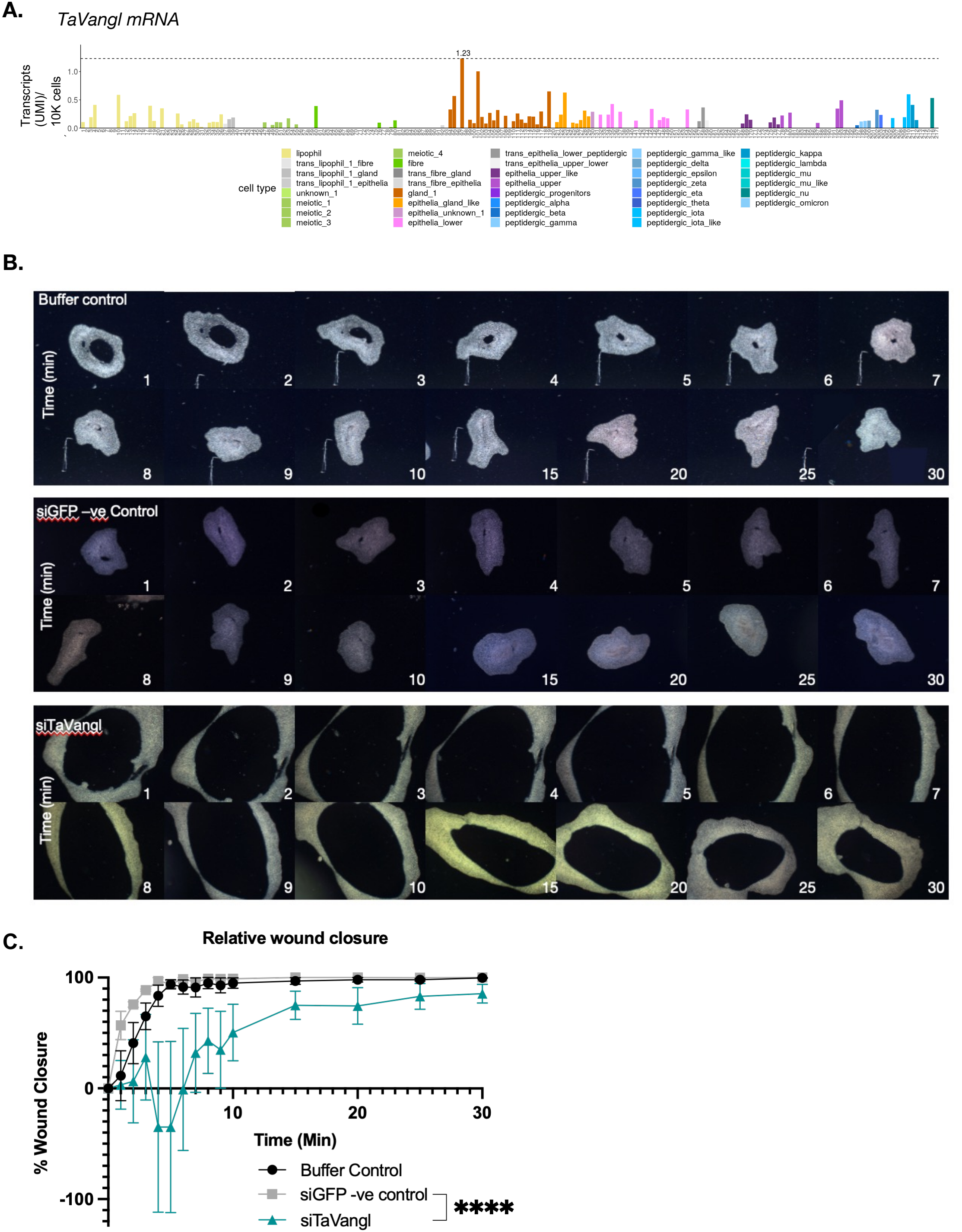
TaVangl is required for wound healing in *Trichoplax* A. mRNA expression of TaVangl in *Trichoplax*. Single cell data was mined from the Placozoan cell atlas (https://sebelab.crg.eu/placozoa_cell_atlas/). Each bar graph represents transcript counts per 10,000 cells with gland cells registering the highest transcript count per cell. **B. Morphological analysis of *Trichoplax* reveals TaVangl is required for wound healing *in vivo*.** Trichoplax were exposed to siRNA for 24 hours before being wounded with an acupuncture needle and measuring their time to heal. DIC Images were taken every minute for the first 10 minutes, then every 5 minutes after until 30minutes had elapsed. Examples of animals repeated in replicate in three independent studies **C. Quantification of wound healing**. DIC contrasting images were fed into a purpose designed wound healing analyser through FIJI. Significance was calculated using paired t-test, with significance being * >0.05 and **** >0.0001. Graph show mean and error bars represent standard error of mean (SEM). Relative wound closure represents time in minutes for an animal to reach full healing (100%). Negative percentages represent the expansion of the wound from its initial wounding size, shown at 0%.

## Discussion

### An ancient role for TaScrib, TaDlg and TaVangl in epithelial function and tissue regeneration in Placozoa

Epithelial sheet homeostasis and regeneration are properties that emerged with multicellularity. The machinery required to hold the epithelial sheet together, and the capacity to rebuild after damage, relies on each cell to have spatiotemporal orientation, governed by cell polarity genes. Cell polarity regulators are a metazoan innovation and did not arise at the same time, with *Dlg* a pre-metazoan gene present in choanoflagellates, whereas *Scrib* and *Vangl* first appear in the earliest multicellular animals^12,14,66^. Whether these cell polarity genes functioned as an integrated module in the first basal metazoans, or were assembled later in the bilaterian lineage is the topic of this study.

Here, we examined the ancient role of cell polarity genes in one of the earliest multicellular organisms, and build on previous work examining the role of cell polarity genes in cnidaria and ctenophores^67–69^. *Trichoplax sp. H2* are unique model organisms to examine cell polarity due to their high percentage of epithelial cells^21^ and containing the majority of the key signalling pathway genes^14,70^. Our data demonstrate conservation at four levels. Structurally, we show sequence identity between the human and *Trichoplax* Scrib and Dlg PDZ domains ranges between 34% and 65%, yet despite these differences the crystal structures of *Trichoplax* Scrib and Dlg PDZ domains and folds are near identical to their human counterparts, including the canonical PDZ-binding motif (PBM) ligand binding site. At a molecular interaction level, we observe TaScrib and TaDlg PDZ domains bind the TaVangl PBM with affinities between 13.2 μM and 24.0μM, comparable to those reported for human SCRIB and VANGL2^62^, and the atomic contacts that mediate binding are widely shared. At a cellular level, TaScrib and TaDlg co-localise to the lateral borders of epithelial cells, as they do in *Drosophila* and mammalian epithelia^26^. At an organismal level, depletion of TaScrib, TaDlg or TaVangl each hinders wound closure. Further, TaScrib restores both wound healing and directed migration properties to SCRIB^(-/-)^ human epithelial cells. The functional relationship between these three proteins therefore is highly conservd throughout animal evolution and appears to have been in place at, or close to, the origin of epithelia.

Given that most of Scrib and Dlg interactions are mediated by their PDZ domains, these were the focus of the structural analysis. Structural conservation extends beyond the fold itself to the atomic contact points that mediate ligand binding. Superimposition of the TaScrib PDZ1 and PDZ2 complexes with their human SCRIB:VANGL2 equivalents yielded RMSD values of 0.618Å and 0.466Å respectively, and the hydrogen bonding networks are, for the most part, shared. This suggests the binding groove and its ligand may have been constrained by selection, with the geometry of the interface constrained over the metazoan evolution rather than the fold alone being retained.

Domain architecture nonetheless varies across the basal metazoans. The L27 domain is absent from Dlg in *Trichoplax sp. H1*, *Trichoplax sp. H2* and *Trichoplax reptans*, and the GuK domain is absent in ctenophores^14^, whereas domain organisation is highly conserved between *D. melanogaster*, *C. elegans*, *M. musculus* and *H. sapiens*^12^. Scribble emerged within the early diverging metazoans, with Cnidaria and *Trichoplax* Scrib carrying four PDZ domains, the Porifera species examined carrying three PDZ domains, and ctenophore Scribble yet to be identified^14,70^. The Scribble module therefore appears in Placozoa in as close to its minimal recognisable form, which makes the functional conservation we observe more striking.

We show that the structural integrity of *Trichoplax* epithelia and the capacity of the animal to close and regenerate a wound, is profoundly impacted by loss of TaScrib, TaDlg or TaVangl. The upper and lower epithelial layers of *Trichoplax* maintain tissue integrity through adherens junctions^71^ that connect adjacent cell sheets and the diffusion of macromolecules, particularly calcium ions, across these junctions and is a key determinant of epithelial stability^72^. Analysis of *Trichoplax* epithelial mechanics has demonstrated an ultra-fast contractile capacity, aided by a tissue architecture that reduces the load borne by each individual cell^73^. The capacity for *Trichoplax* to contract in an actively cohesive manner goes hand-in-hand with the animal’s ability to heal within a short period^58^. Depletion of TaScrib, TaDlg or TaVangl delayed wound healing in every case, indicating that all three genes are required for wound healing.

### How do TaScrib, TaDlg and TaVangl regulate wound healing in Placozoa?

The kinetics and response in *Trichoplax* to a wound sheds light on some of the mechanisms responsible for wound healing. Control animals typically resolved a needle wound within 30 minutes, with most of the closure occurring in the first 15 minutes. This timeframe is too short for a proliferative contribution of any consequence, and repair most likely occurs through the rearrangement, contraction and migration of cells that are already present. If repair is mediated predominantly by mechanical mechanisms, the phenotypes we observe likely reflect effects on the contractile apparatus as well as on the tensile integrity of the epithelium. Previous work has shown that the *Trichoplax* epithelium behaves as a living active solid capable of ultra-fast contraction^73^, consistent with a role for epithelial mechanics in rapid tissue repair. Furthermore, its capacity to sustain tension without fracturing is a property of the tissue as a whole^74^. Both TaDlg and TaVangl depleted animals lost the ability to contract, and TaVangl depleted animals frequently expanded beyond the original wound, indicating that these genes act upstream of, or upon, the machinery responsible for tension across the epithelial sheet. Contractile structures such as F-actin are essential for wound contraction^75^. Scrib is required for F-actin polymerisation at presynaptic junctions^76^ and plays a key role in regulating the cortical actin cytoskeleton^77^, suggesting that the failure of Scrib-depleted animals to heal may result from impaired actin-dependent contractility. Likewise, Vangl2 acts on the actomyosin network during apical constriction and epithelial sheet movement in mammals^77^, consistent with a conserved role for PCP components in regulating the mechanical forces required for epithelial repair^78^. Given the established role of Vangl proteins in regulating actomyosin dynamics, these findings provide a plausible mechanism through which TaVangl loss abolishes contractility in *Trichoplax*.

Depletion of Scrib, Dlg and Vangl each produced a distinct phenotype. It was observed that TaScrib depletion produced a period of arrest between one and three minutes before the animal resumed the expansion and contraction movements seen in controls. TaDlg depletion produced a more pronounced phenotype, with animals losing the capacity to contract and displaying longer periods of arrest and stasis with limited movement and rotation. TaVangl depletion produced the most severe phenotype, with contractility almost entirely ablated over 30-minutes. We can consider that the three proteins may converge on the contractile machinery but engage different downstream effectors, so that TaScrib is required principally for the initial orientation of the response while TaDlg and TaVangl are required for contraction itself. Alternatively, the differences may reflect the cell types in which each gene is required.

### Additional roles for TaScrib, TaDlg and TaVangl in Placozoa

TaScrib and TaDlg localise to the lateral borders of epithelial cells in the dorsal epithelium in a reticular pattern, consistent with the documented localisation of Scrib in *Drosophila* epithelial cells^79^ and of SCRIB and DLG1 in human epithelia^26,51,52^. The dorsal epithelial cells are the cells most comparable to human epithelial skin cells in barrier formation and in the presence of cilia. Therefore, this appears to be an ancient and conserved localisation; however, their localisation was not uniform across all cell types. In the middle of the animal, TaScrib shows condensed aggregates localised to the nucleus of fibre cells, whereas TaDlg is expressed cortically in fibre cells (**Supp Figs 2**). Based on TEM imaging, this localisation is consistent with a mitochondrial cluster previously reported in *Trichoplax* fibre cells^21^, although further ultrastructural work will be needed to resolve it.

Fibre cells are directly relevant to the phenotypes we observe. They have been implicated in wound healing as macrophage-like cells that engulf debris and participate in repair^58^, and the divergent localisation of TaScrib and TaDlg within them raises the possibility that part of the difference between the TaScrib and TaDlg phenotypes originates outside the epithelium. We cannot currently exclude contributions from gland or lipophil cells, as *TaVangl* mRNA is expressed most strongly in gland cells, raising the possibility that these cells contribute to the observed phenotype (**Fig 6A**).

There is bilaterian precedent for the same proteins acting in different cell types. Loss of Dlg1 in mice produces craniofacial defects including cleft palate, a phenotype with a substantial mesenchymal contribution^80^, while Vangl2 acts both within the neuroepithelium and in adjacent mesenchyme during neural tube closure^41,81^. Placozoans have no mesenchyme^13,51^, but they do possess non-epithelial cell types in which both TaScrib and TaDlg are expressed, and the bilaterian pattern suggests that partitioning of function between cell types is itself an old feature of this module. Distinguishing between these possibilities will require genome-engineering approaches such as CRISPR, which can provide precise spatiotemporal control of gene expression in specific tissues.

## Concluding remarks

Here we describe methodologies to analyse cell polarity genes in Placozoans. We show the effective use of RNAi approaches and wound healing techniques in *Trichoplax sp. H2*. Our research indicates that the early branching metazoan *Trichoplax* has conserved cell polarity genes showing remarkable structural and functional conservation with their human counterparts, from individual hydrogen bonds through to whole-animal behaviour. The Placozoan model offers considerable flexibility given its simple body plan, high regenerative capability, robustness in culture and small size, and single-cell transcriptomics provides a wealth of information on its cell types, functions and signalling. Single-cell profiling following chemical or genetic perturbation will be essential to establish how different cells contribute to the phenotypes we report. The appearance of many cell polarity genes in *Trichoplax* and other basal metazoans highlights their significance in the emergent properties of epithelial integrity, multicellular polarisation and coordination, traits not observed in unicellular organisms. Examining models of early unicellular aggregation, and how loss of unicellular polarity genes such as Dlg or ectopic expression of new multicellular polarity genes such as Scrib affects aggregation and emergent multicellular behaviour, may provide insight into how these protein modules evolved to permit multicellularity and epithelial formation.

## Acknowledgements

We would like to acknowledge the assistance of the La Trobe University Bioimaging facility for their support in this project, the Blairgowrie Yacht Squadron for access to their marina for animal collection and Parks Victoria for their support in securing permits.

## Author Contributions

Bree A. Wright (BAW): Conceptualization, Data curation, Formal analysis, Investigation, Methodology, Visualization, Writing – original draft, Writing – review & editing

Janesha Maddumage (JM): Data curation, Formal analysis, Investigation, Methodology, Visualization, Writing – review & editing

Patrick O. Humbert (POH): Conceptualization, Data curation, Methodology, Resources, Supervision, Validation, Visualization, Writing – review & editing

Mark Kvansakul (MK): Conceptualization, Data curation, Resources, Supervision, Validation, Writing – review & editing

Bernd Schierwater (BS): Conceptualization, Methodology, Supervision, Writing – review & editing

Rebecca Stephens (RS): Data curation, Investigation, Validation, Writing – review & editing

Samantha Melrose (SM): Investigation, Writing – review & editing

Lucas Newton (LN): Investigation, Writing – review & editing

Hans-Jurgen Osigus (H-JO): Investigation, Methodology, Writing – review & editing

A. Sebé-Pedrós: Methodology, Writing – review & editing

## Data availability

All data are available in the main text or the supplementary materials.

Coordinate files have been deposited in the Protein Data Bank with the accession codes listed in key resources

## Supplementary Information

**Supplementary Figure 1.**
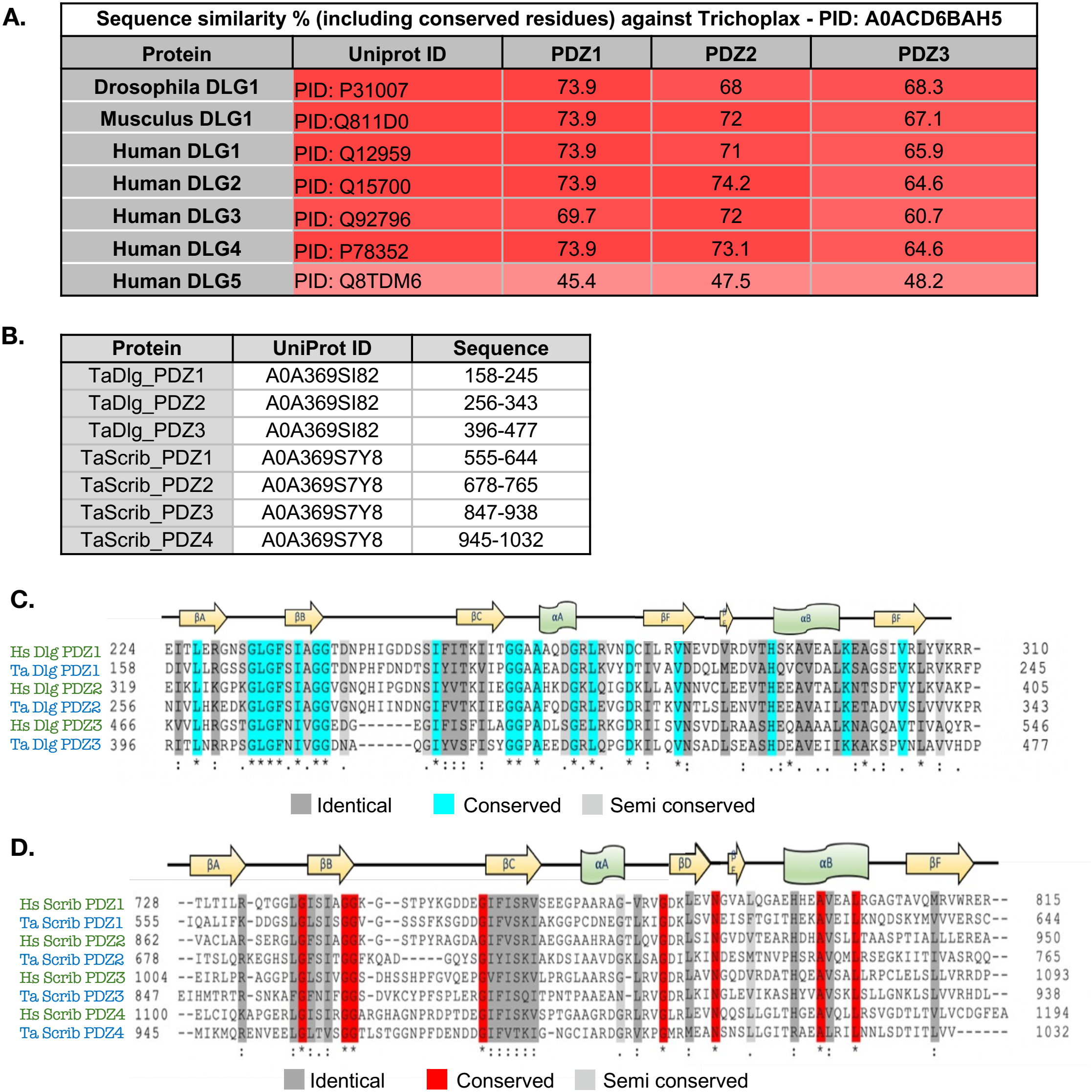
Sequence similarity between Trichoplax and human DLG and SCRIB PDZ domains. **A.** sequence similarity including conserved residues of *Trichoplax Dlg* gene against Drosophila, mouse and Human DLG PDZ domains. The darker the red, the closer in percentage similarity between genes **B.** Uniprot sequence IDs and PDZ regions utilised in this study **C.** Sequence alignment and comparison of Human DLG PDZ domains with Trichoplax Dlg PDZ domains. Identical residues are represented in Cyan, conserved residues are shown in grey and semi-conserved are represented with pale grey. **D.** Sequence alignment and comparison of Human SCRIB PDZ domains with Trichoplax Scrib PDZ domains. Identical residues are represented in red, conserved residues are shown in grey and semi-conserved are represented with pale grey.

**Supplementary Figure 2.**
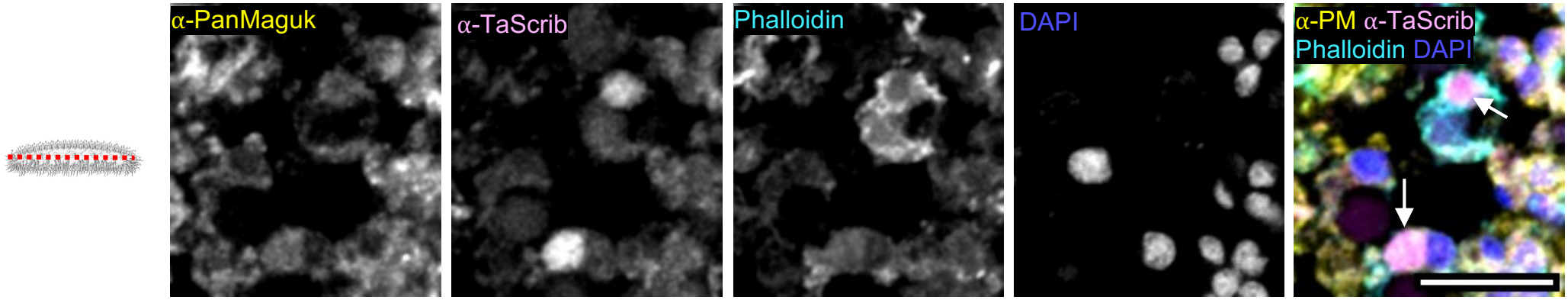
Perinuclear localisation of TaScrib in *Trichoplax* fiber cells. Post fixation, untreated *Trichoplax* sp. H2 animals were stained with α-PanMAGUK (yellow), α-TaScrib (magenta) to determine their localisation within the animal. It was found that localisation of TaScrib in fibre cells appears as punctate signal in the middle of the animal (white arrows). This can be observed from the dorsal view Orthogonal view consists of median-averaged projection of 10 images in z-stack taken on confocal. Scale bar represents 5μM.

**Supplementary Figure 3.**
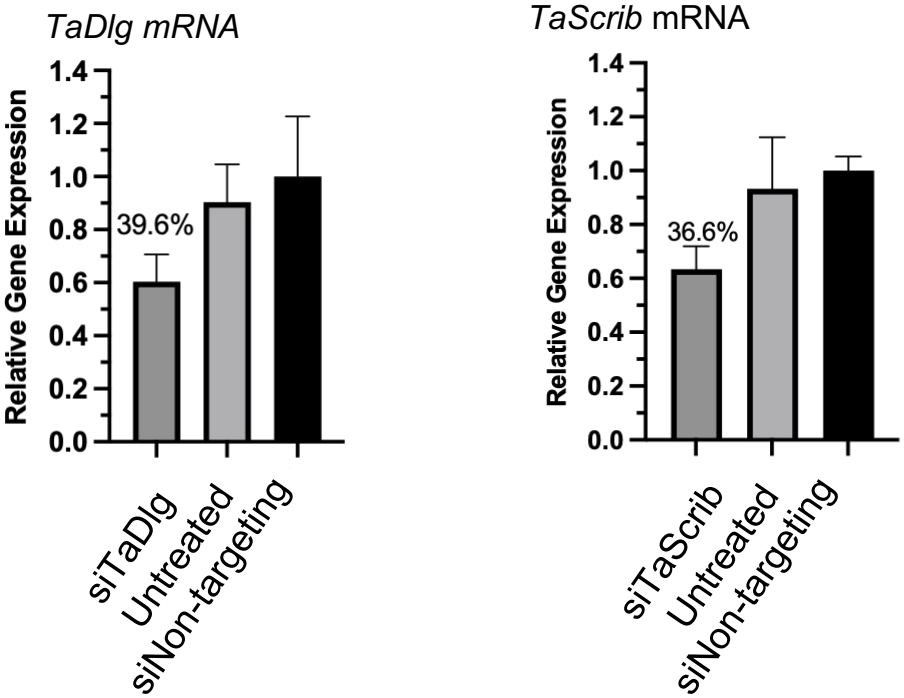
Quantitation of mRNA expression in TaDlg and TaScrib siRNA knockdown animals. Confirmation of siRNA knockdown in *Trichoplax sp. H2* confirmed by qPCR, measuring mRNA expression of *TaDlg* and *TaScrib* genes. qPCR results were analysed for relative gene expression using ΔΔCT method and normalised to non-targeting siRNA control. Graph represents results from three technical replicatesover three independent experiments.

**Supplementary Figure 4.**
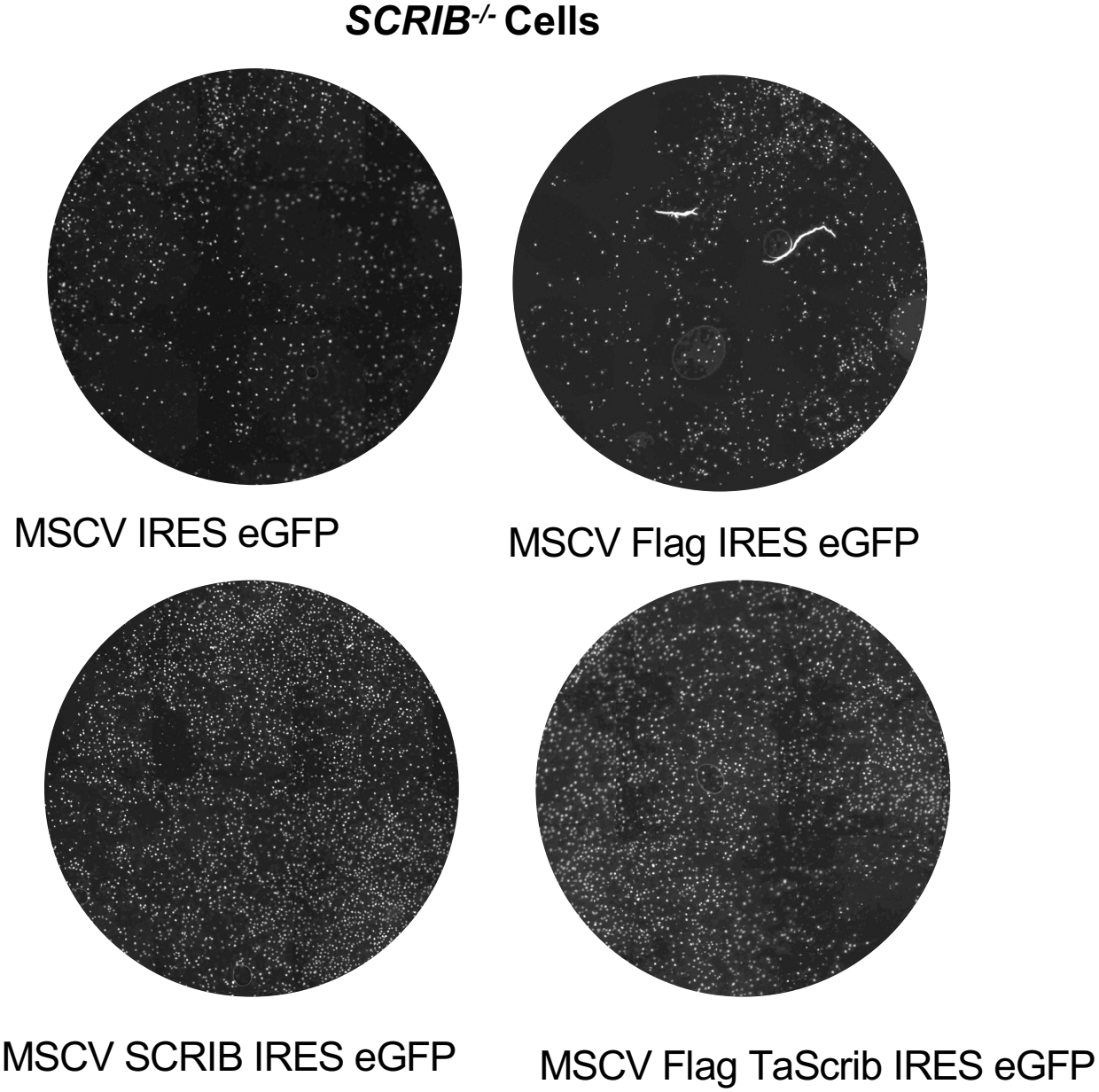
MCF10A SCRIB^-/-^ Transwell migration assays. Images used to quantify 3D transwell assay of MCF10A SCRIB^-/-^ mammary epithelial cells. Prior to fixation, the tops of each of the wells were cleaned to remove unmigrated cells. Migrated cells were fixed and stained with nuclear DAPI before being imaged with confocal. Each image was created through stitching then total cells counted using custom made nuclei cell counter software in FIJI.

**Supplementary Figure 5.**
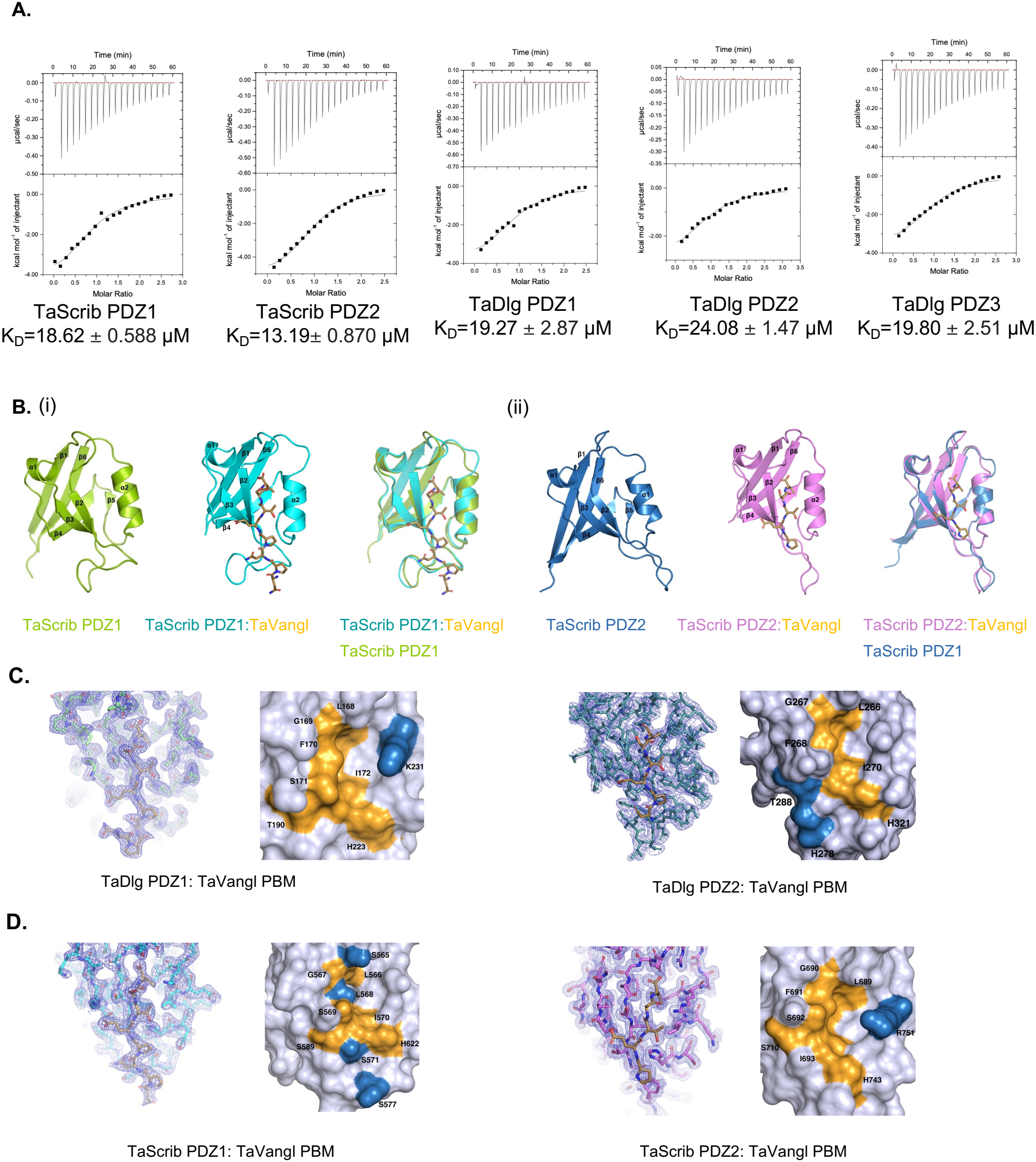
Binding of the TaVangl PBM to TaSCrib and TaDlg PDZ domains. **A.** Isothermal calibration titration curves of (i) TaDlg PDZ1, TaDlg PDZ2, TaDlg PDZ3, and (ii) TaScrib PDZ1 and TaScrib PDZ2 with TaVangl PBM peptide, respectively. **B.** (i) TaScrib PDZ1 in its free form, when bound with TaVangl PBM and the overlay, showing no significant movement in secondary binding structures. Superimposition of TaScrib PDZ1:TaVangl PBM with its free form has an RMSD of 0.470 Å over 82 Ca atoms. (ii) TaScrib PDZ2 in its free form, when bound with TaVangl PBM and the overlay, showing no significant movement in secondary binding structures. Superimposition of TaScrib PDZ2:TaVangl PBM with its free form has a RMSD0.428 Å over 78 Ca atoms. **C.** Density maps were produced for TaDlg PDZ domains and their interactions with TaVangl PBM. The interactions that mediate APC PBM binding to human DLG1 PDZ are also used in TaDLG PDZ1:TaVang PBM binding, including: L168^PDZ1^, G169^PDZ1^, F170^PDZ1^ S171^PDZ1^, I172^PDZ1^, T190^PDZ1^ and H223^PDZ1^, and shared interactions were found for L266^PDZ2^, G267^PDZ2^, F268^PDZ2^, I270^PDZ2^ and H321^PDZ2^ to mediate DLG PDZ2:PBM interactions. **D.** Density maps were produced for TaScribble PDZ domains and TaVangl PBM. The residues L566, G567, S569, I570, S 589 and H622 that create the binding groove of TaScrib PDZ1: TaVangl PBM remain conserved when compared to human SCRIB PDZ1:VANGL1 PBM binding. Unique binding sites were identified in TaScrib PDZ1: TaVangl PBM - S565, L568, S571 and S577, while R751 is the only unique binding site in TaScrib PDZ2: TaVangl PBM.

**Supplementary Figure 6.**
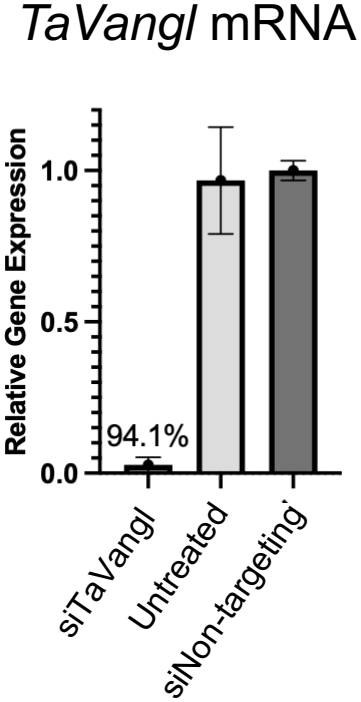
Quantitation of TaVangl siRNA knockdown. Confirmation of siRNA knockdown confirmed by qPCR, measuring RNA expression of genes. qPCR results were analysed for relative gene expression using ΔΔCT method and normalised to non-targeting control. Graph represents results from 3 independent technical replicates over three independent experiments.

**Supplementary Video 1.**
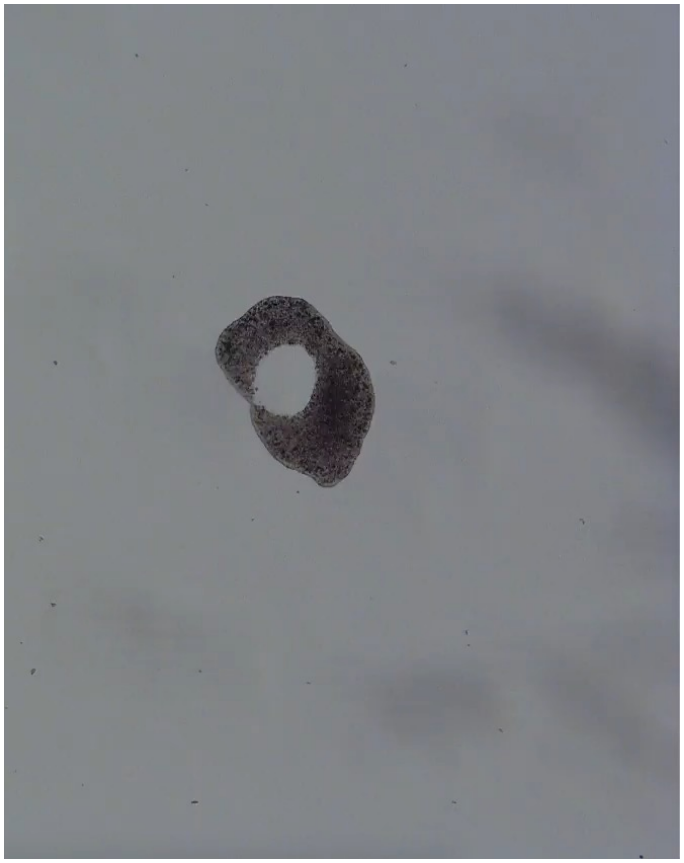
Wound Healing in *Trichoplax*, movements and contractions. Wound healing of *Trichoplax* with Differential interference contrast (DIC) microscopy shows untreated animal going through a series of expansions, contractions and rotations as part of its healing pricess following the wound created by acupuncture needle . The movie has been sped up 60 times speed and shows healing over a 15 minute period.

**Supplementary Table 1.** X-Ray refinement statistics of TaDlg PDZ1 and TaDlg PDZ1:TaVangl. Values in parentheses are for the highest resolution shell.

|  | **TA_Dlg_PDZ1** | **TA_Dlg_PDZ1: TA_Vangl** |
|---|---|---|
| **Data collection** |  |  |
| **Space group** | P 1 21 1 | P1 |
| **Cell dimensions** |  |  |
| **a, b, c (Å)** | 34.96 52.63 43.01 | 34.70 47.95 50.84 |
| **a, b, g (°)** | 90.00 90.00 90.00 | 85.25 72.08 69.17 |
| **Wavelength (Å)** | 0.9537 | 0.9537 |
| **Resolution (Å)** | 42.95-2.13 (2.19-2.13) | 44.80-2.20 (2.27-2.20) |
| **R<sub>sym</sub> or R<sub>merge</sub>** | 0.036 (0.147) | 0.114 (0.552) |
| **I / sI** | 20.7 (6.3) | 7.7 (2.3) |
| **CC(1/2)** | 1.000 (0.989) | 0.992 (0.816) |
| **Completeness (%)** | 99.6 (96.3) | 97.7 (97.2) |
| **Redundancy** | 6.7 (6.6) | 3.6 (3.7) |
| **Refinement** |  |  |
| **Resolution (Å)** | 42.95-2.13 (2.206-2.13) | 32.38-2.2 (2.279-2.2) |
| **No. reflections** | 8820 (886) | 14438 (1431) |
| **R<sub>work</sub> / R<sub>free</sub>** | 0.1930/ 0.2461 | 0.2151/0.2634 |
| **No. non-hydrogen atoms** | 1446 | 3038 |
| **Protein** | 1336 | 2882 |
| **Ligand/ion** | - | 27 |
| **Water** | 110 | 135 |
| **B-factors** |  |  |
| **Protein** | 36.97 | 26.85 |
| **Ligand/ion** | - | 35.31 |
| **Water** | 40.08 | 26.61 |
| **R.m.s. deviations** |  |  |
| **Bond lengths (Å)** | 0.003 | 0.005 |
| **Bond angles (°)** | 0.55 | 0.78 |
| **Ramachandran plot (%)** |  |  |
| **Favored** | 98.31 | 96.22 |
| **Allowed** | 1.69 | 3.51 |
| **Disallowed** | 0.00 | 0.27 |

**Supplementary Table 2.**
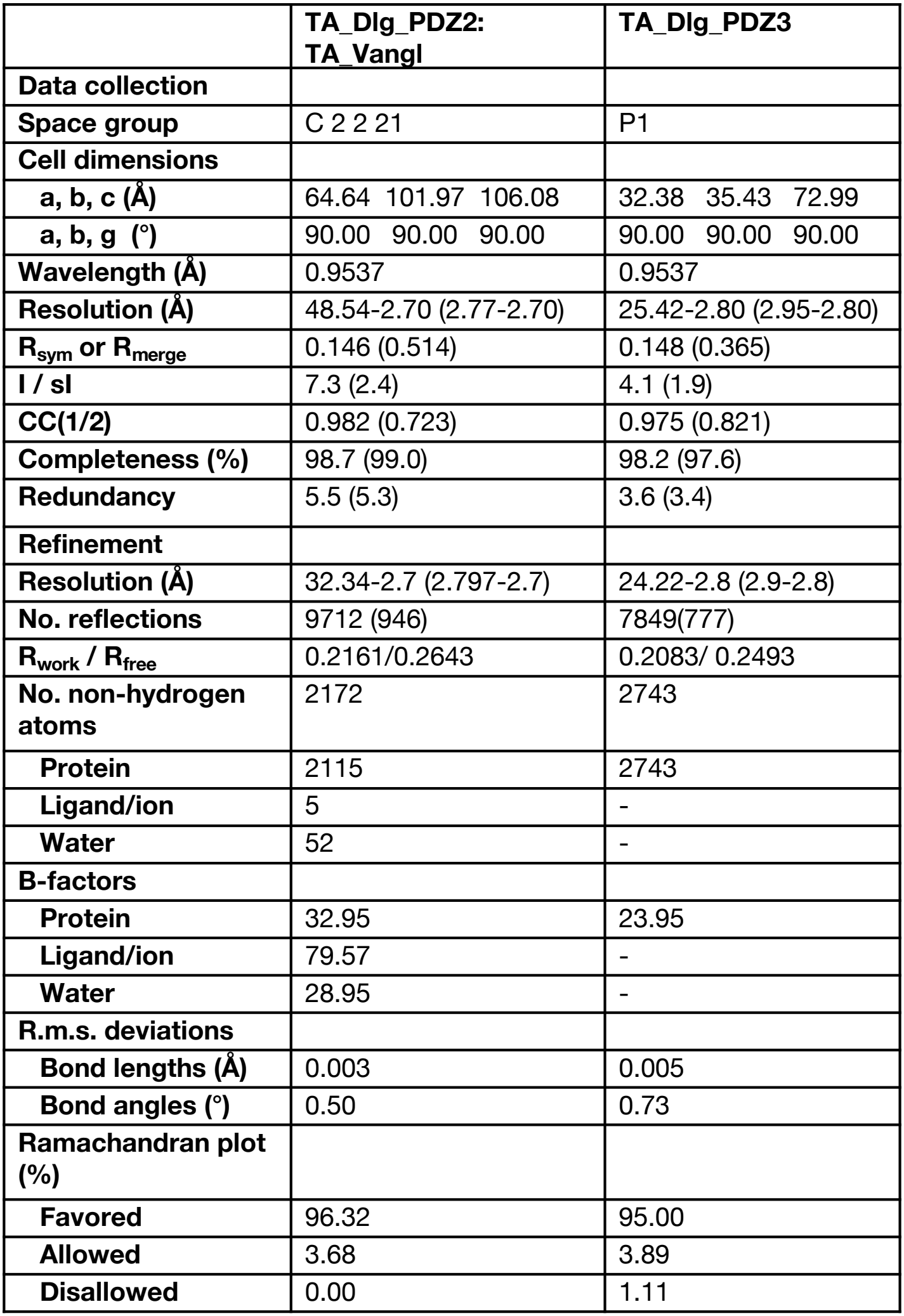
X-Ray refinement statistics of TaDlg PDZ2:TaVangl and TaDlg PDZ3. Values in parentheses are for the highest resolution shell.

|  | **TA_Dlg_PDZ2: TA_Vangl** | **TA_Dlg_PDZ3** |
|---|---|---|
| **Data collection** |  |  |
| **Space group** | C 2 2 21 | P1 |
| **Cell dimensions** |  |  |
| **a, b, c (Å)** | 64.64 101.97 106.08 | 32.38 35.43 72.99 |
| **a, b, g (°)** | 90.00 90.00 90.00 | 90.00 90.00 90.00 |
| **Wavelength (Å)** | 0.9537 | 0.9537 |
| **Resolution (Å)** | 48.54-2.70 (2.77-2.70) | 25.42-2.80 (2.95-2.80) |
| **R<sub>sym</sub> or R<sub>merge</sub>** | 0.146 (0.514) | 0.148 (0.365) |
| **I / sI** | 7.3 (2.4) | 4.1 (1.9) |
| **CC(1/2)** | 0.982 (0.723) | 0.975 (0.821) |
| **Completeness (%)** | 98.7 (99.0) | 98.2 (97.6) |
| **Redundancy** | 5.5 (5.3) | 3.6 (3.4) |
| **Refinement** |  |  |
| **Resolution (Å)** | 32.34-2.7 (2.797-2.7) | 24.22-2.8 (2.9-2.8) |
| **No. reflections** | 9712 (946) | 7849(777) |
| **R<sub>work</sub> / R<sub>free</sub>** | 0.2161/0.2643 | 0.2083/ 0.2493 |
| **No. non-hydrogen atoms** | 2172 | 2743 |
| **Protein** | 2115 | 2743 |
| **Ligand/ion** | 5 | - |
| **Water** | 52 | - |
| **B-factors** |  |  |
| **Protein** | 32.95 | 23.95 |
| **Ligand/ion** | 79.57 | - |
| **Water** | 28.95 | - |
| **R.m.s. deviations** |  |  |
| **Bond lengths (Å)** | 0.003 | 0.005 |
| **Bond angles (°)** | 0.50 | 0.73 |
| **Ramachandran plot (%)** |  |  |
| **Favored** | 96.32 | 95.00 |
| **Allowed** | 3.68 | 3.89 |
| **Disallowed** | 0.00 | 1.11 |

**Supplementary Table 3.**
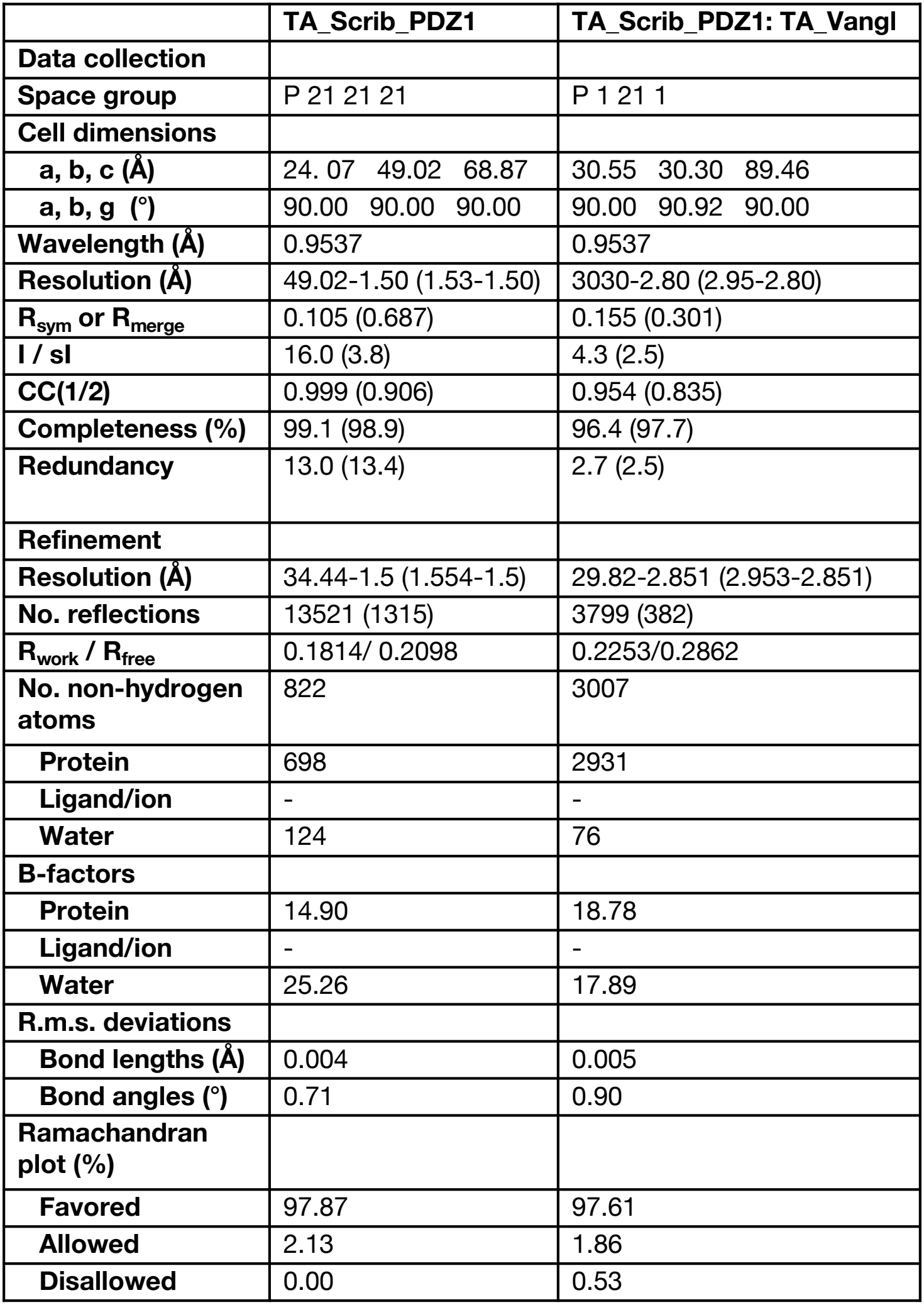
X-Ray refinement statistics of TaScrib PDZ1 and TaScrib PDZ1:TaVangl. Values in parentheses are for the highest resolution shell.

**Supplementary Table 4.** X-Ray refinement statistics of TaScrib PDZ2 and TaScrib PDZ2:TaVangl. Values in parentheses are for the highest resolution shell.

|  | **TA_Scrib_PDZ2** | **TA_Scrib_PDZ2: TA_Vangl** |
|---|---|---|
| **Data collection** |  |  |
| **Space group** | P1 | P 1 21 1 |
| **Cell dimensions** |  |  |
| **a, b, c (Å)** | 32.83 32.95 42.80 | 42.30 43.39 71.3 |
| **a, b, g (°)** | 93.64 95.55 113.67 | 90.00 91.08 90.00 |
| **Wavelength (Å)** | 0.9537 | 0.9537 |
| **Resolution (Å)** | 29.99 – 2.12 (2.12-2.12) | 43.39 - 1.15 (1.15 - 1.15) |
| **R<sub>sym</sub> or R<sub>merge</sub>** | 0.092 (0.651) | 0.035 (1.328) |
| **I / sI** | 5.5 (1.1) | 7.5 (0.4) |
| **CC (1/2)** | 0.992 (0.610) | 0.999 (0.337) |
| **Completeness (%)** | 97.5 (96.4) | 99.5 (94.6) |
| **Redundancy** | 3.3 (2.6) | 3.6 (2.7) |
| **Refinement** |  |  |
| **Resolution (Å)** | 29.73 - 2.115 (2.191-2.115) | 42.3 - 1.15 (1.191 - 1.15) |
| **No. reflections** | 8988 (877) | 91156 (8656) |
| **R<sub>work</sub> / R<sub>free</sub>** | 0.2334 /0.2520 | 0.1770 /0.2113 |
| **No. non-hydrogen atoms** | 1444 | 2379 |
| **Protein** | 1396 | 2096 |
| **Ligand/ion** | - | 35 |
| **Water** | 48 | 256 |
| **B-factors** |  |  |
| **Protein** | 40.53 | 26.03 |
| **Ligand/ion** |  | 87.40 |
| **Water** | 41.07 | 36.19 |
| **R.m.s. deviations** |  |  |
| **Bond lengths (Å)** | 0.008 | 0.019 |
| **Bond angles (°)** | 0.91 | 1.54 |
| **Ramachandran plot (%)** |  |  |
| **Favored** | 97.80 | 98.90 |
| **Allowed** | 1.65 | 1.10 |
| **Disallowed** | 0.55 | 0.00 |

